# Peptide Recognition by PCSK9 Proceeds through a Peripheral Gateway rather than the Cryptic P′ Groove

**DOI:** 10.64898/2026.12.09.772523

**Authors:** Subinoy Adhikari, Bhupendra R. Dandekar, Jagannath Mondal

**Author notes:** These authors contributed equally to this work (Subinoy Adhikari, Bhupendra R. Dandekar).

## Abstract

Peptide inhibitors are often built to copy a native epitope, yet bind far more weakly than the receptor they mimic, and the bound structure does not say why. We address this for Pep2-8, a phage-derived mimic of the LDL-receptor EGF-A epitope that inhibits PCSK9 with micromolar affinity. Resolving how it finds its site requires the rare, short-lived encounters that precede binding, which 191 *µ*s of unbiased molecular dynamics samples but revisits too rarely for a kinetic model to converge. We therefore trained a generative pre-trained transformer (GPT) on the simulated dynamics and used it to extend them, supplying the missing transition statistics. The augmented model converges at a threefold shorter lag time, passes consistency tests the unaugmented model fails, and improves the estimated dissociation constant by almost an order of magnitude. Pep2-8 reaches its site indirectly: direct docking onto the orthosteric interface carries only 2.8% of the binding flux, whereas 71% passes through a peripheral gateway at Loop I, entered from solution or via the furin-cleavage loop. The P′ helix stays in its groove throughout, so productive binding does not require the cryptic pocket to open. Pep2-8 samples four surfaces in all, three of them functionally annotated, so its modest affinity reflects competition among them rather than a deficient interface. Affinity may therefore be gained by silencing the competing surfaces rather than by refining the intended one.

**Graphical Highlight:** 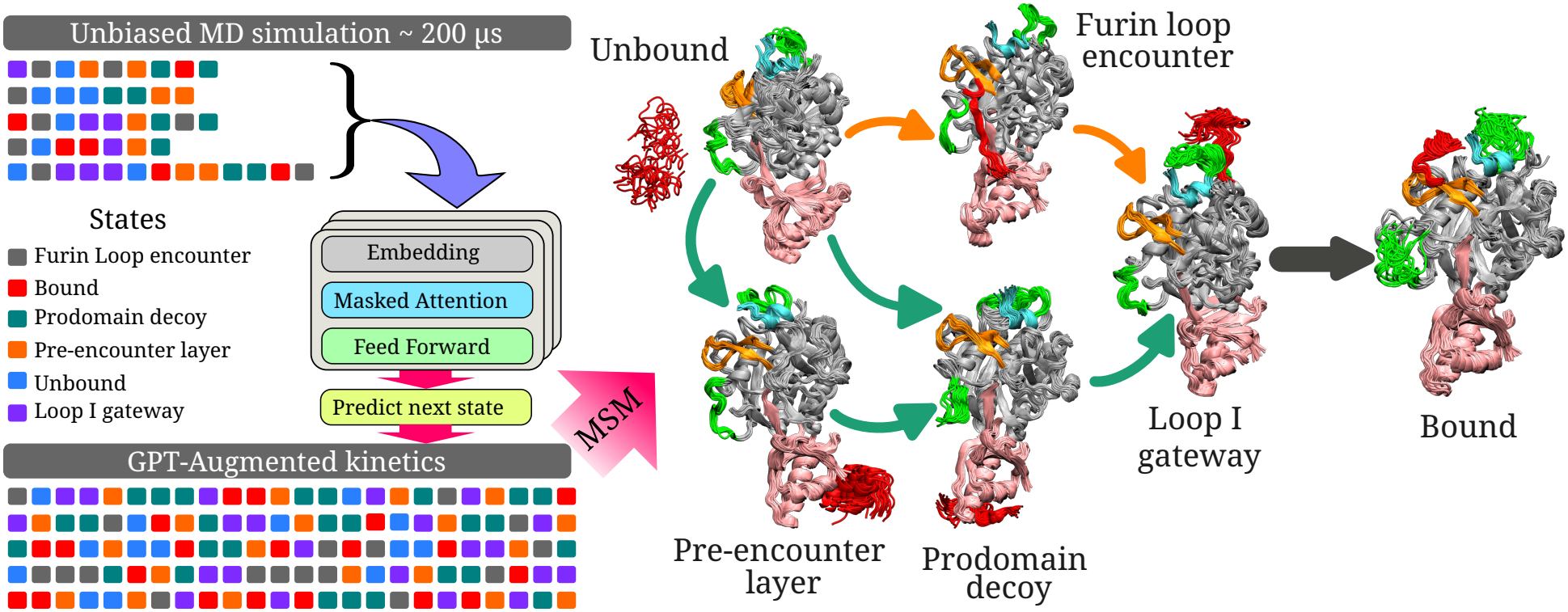

## Introduction

Low-density lipoprotein cholesterol (LDL-C) is a causal risk factor for atherosclerotic cardiovascular disease. The clinical benefit of lipid-lowering therapy is proportional to the magnitude and duration of circulating LDL-C reduction, largely independent of the mechanism by which this reduction is achieved.^1–4^ Plasma LDL-C concentrations are regulated primarily through hepatic clearance mediated by the low-density lipoprotein receptor (LDLR). Following recognition and capture of LDL particles at the cell surface, LDLR releases its cargo in the acidic endosomal environment through a rearrangement involving its ligand-binding and *β*-propeller modules, before recycling to the plasma membrane for subsequent rounds of uptake.^5–7^ Consequently, the balance between receptor recycling and degradation has a substantial influence on circulating LDL-C, as demonstrated by the spectrum of familial hypercholesterolaemia-associated mutations that compromise LDLR function.^5,8^

Proprotein convertase subtilisin/kexin type 9 (PCSK9) is a major post-translational regulator of this receptor cycle.^9,10^ Its physiological significance was established through human genetics: gain-of-function variants cause autosomal dominant hypercholesterolaemia,^11^ whereas loss-of-function variants are associated with lifelong reductions in LDL-C and coronary event rates.^12–14^ Structural studies have established the basis of the PCSK9-LDLR interaction. The catalytic domain of PCSK9 engages EGF-A through a shallow, solvent-exposed interface formed primarily by the *β*13-*β*14 strands, with additional contributions from Arg194, Asp238 and the N-terminal region of the P′ helix (Figure 1(a)).^15^

**Figure 1:**
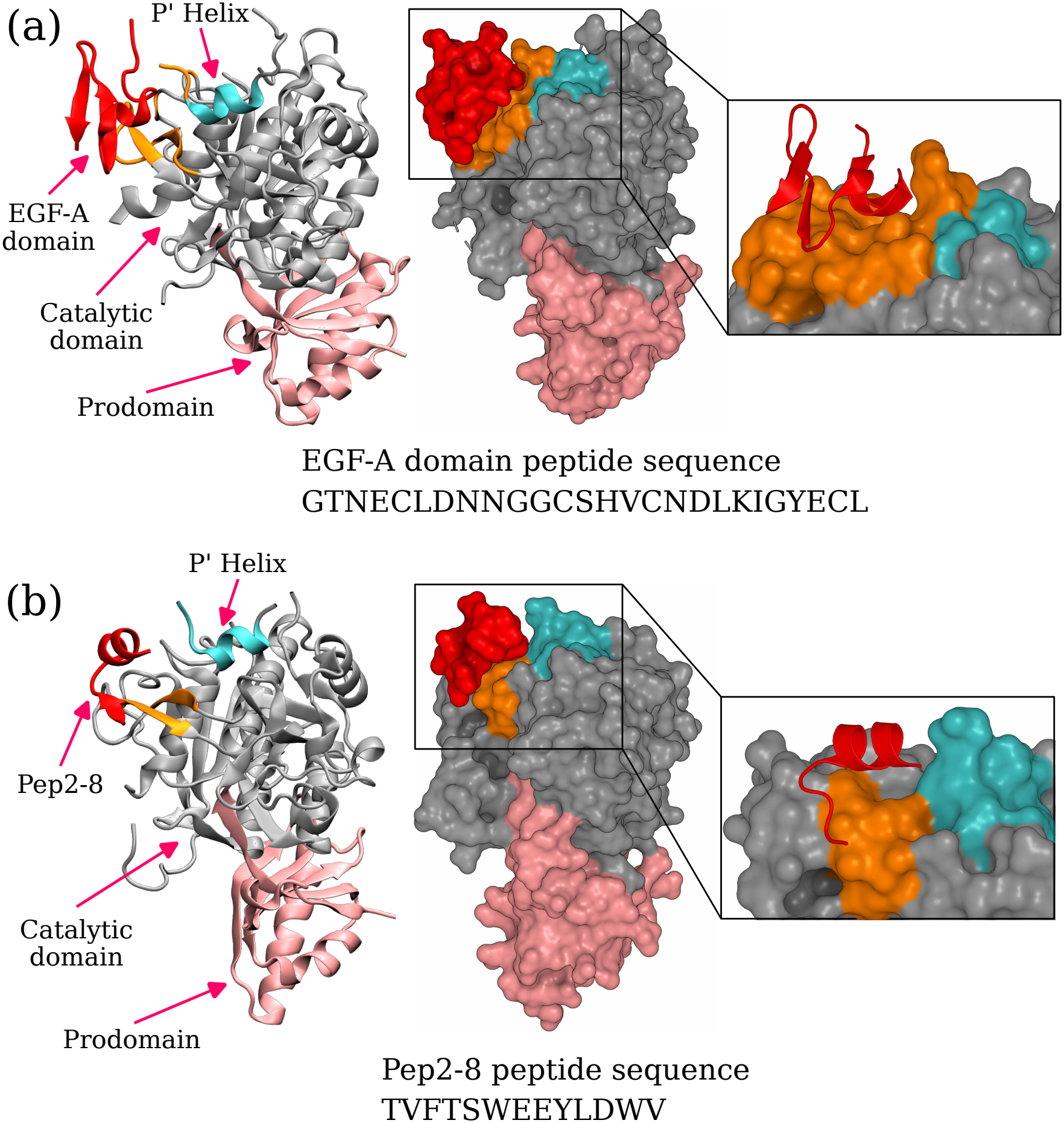
**(a)** Crystal structure of the PCSK9-EGF-A complex (PDB 4NE9, chains B, C, and D). The catalytic domain (residues 153-452) is grey, the prodomain (61-152) pink, and the LDL receptor EGF-A domain red. Orange highlights catalytic-domain residues which make contacts with EGF-A: the *β*13-*β*14 epitope (367-381), the N-terminal turn of the P′ helix (153-155), Arg194, and Asp238. The remaining P′ helix (156-162), retained in the groove after cleavage between Gln152 and Ser153, is cyan. **(b)** Crystal structure of PCSK9(ΔCRD) bound to Pep2-8 (PDB 4NMX), shown in a comparable orientation and colour scheme: prodomain (chain A, residues 61-152) pink, catalytic domain (chain B, residues 153-446) grey, Pep2-8 (chain Z) red, and P′ helix (153-162) cyan. The peptide-binding strands *β*13 (368-371) and *β*14 (379-382) are orange. Pep2-8 occupies the receptor-binding surface engaged by EGF-A in (a), serving as a structural surrogate for the receptor.

Importantly, the structural environment surrounding the EGF-A-binding interface is shaped not only by LDLR recognition but also by several regulatory elements intrinsic to PCSK9. Autocatalytic cleavage between Gln152 and Ser153 leaves the P′ helix positioned within a groove immediately adjacent to the EGF-A-binding surface (Figure 1(a)). Displacement of this helix exposes a cryptic pocket that has subsequently been exploited in several ligand-discovery efforts targeting the catalytic domain.^16–19^

The therapeutic potential of disrupting PCSK9 function has been demonstrated by monoclonal antibodies that block the EGF-A interaction or target the CHRD, as well as by RNA interference approaches that suppress PCSK9 expression.^20–23^ Peptides offer a promising alternative because their larger interaction surfaces and conformational adaptability allow them to engage protein-protein interfaces.^24,25^ Among these inhibitors, Pep2-8 provides a particularly informative model of orthosteric recognition. The peptide reproduces key secondary-structure elements of EGF-A involved in PCSK9 recognition, occupies the same binding surface, buries a comparable solvent-accessible area and inhibits the interaction competitively (Figure 1(b)).^15,26^ In this sense, Pep2-8 represents a minimal peptide-based mimic of the receptor’s recognition mode. Nevertheless, its affinity remains in the micromolar range, substantially weaker than that of therapeutic antibodies and its own conformationally constrained and macrocyclic derivatives.^26–28^ The structural basis of this difference remains incompletely understood. This is the question we address: *why does a faithful structural mimic of the receptor epitope bind so weakly?*

Unbiased atomistic molecular dynamics (MD) simulations, combined with Markov state models (MSMs), provide a framework for resolving protein-binding pathways and identifying transient, non-native intermediates that are not captured in experimental structures.^29–34^ Transition path theory (TPT) further identifies the dominant routes of association by quantifying the reactive flux between unbound and bound states.^35–38^ These approaches are particularly useful for understanding binding at dynamic protein surfaces, where electrostatic interactions and transient encounters can give rise to multiple competing pathways.^39–42^

A major challenge in MSM-based analysis is ensuring that the dynamics are sufficiently Markovian at the chosen lag time. This is commonly assessed using Chapman-Kolmogorov tests, which compare the predicted and directly estimated evolution of state populations.^37,43,44^ However, when important conformational transitions occur on timescales comparable to or longer than the available trajectories, conventional MSMs may fail to provide reliable kinetic descriptions. Improving the state representation alone does not necessarily overcome this limitation.^45–49^

Here, we introduce a generative approach in which a decoder-only autoregressive transformer, a generative pre-trained transformer (GPT), is trained on discrete MD state sequences to generate long trajectories for MSM construction and Chapman-Kolmogorov validation. By learning temporal dependencies beyond the first-order Markov assumption, the GPT provides a means to investigate memory effects in molecular dynamics. Importantly, generation is restricted to the original state space and does not introduce new molecular configurations or alter the underlying free-energy landscape.

We apply this framework to investigate the binding of the peptide Pep2-8 to PCSK9. Although the final bound pose recapitulates the experimentally observed orthosteric binding site, the association process involves multiple competing interactions with distinct regions of PCSK9. Productive binding proceeds through a gateway involving the mobile loop and its N-terminal shoulder, without requiring opening of the cryptic groove. In parallel, the peptide samples non-native interactions near the furin-cleavage loop and the basic prodomain surface. These alternative binding modes exhibit more diffuse interactions and greater structural fluctuations than the orthosteric complex. Together, our results reveal how competing binding surfaces shape the recognition pathway and provide a framework for investigating the kinetics and structural determinants of peptide binding.

## Results and Discussion

### Conformational Plasticity of PCSK9 Gates Peptide Recognition

To characterize the molecular recognition mechanism underlying Pep2-8 binding to PCSK9, we first performed extensive unbiased atomistic simulations initiated from fully dissociated peptide configurations. In these simulations, Pep2-8 was placed away from the protein surface without any biasing forces, allowing spontaneous recognition events to emerge solely from the underlying protein-peptide interactions.

Representative binding trajectories (Figure 2) reveal spontaneous progression of Pep2-8 from bulk solvent toward near-native bound conformations proximal to the experimentally resolved inhibitory site. In both trajectories, peptide recognition proceeds through an initial diffusional search followed by formation of transient encounter complexes, which subsequently undergo local rearrangement and orientational refinement to form stable bound poses. In Trajectory 1 (Figure 2 (a)), Pep2-8 rapidly collapses into a near-native encounter complex and then undergoes slower reorientation within the binding region before converging to a stable inhibitory pose. By contrast, Trajectory 2 (Figure 2 (b)) follows a more heterogeneous route, involving prolonged exploration of partially bound intermediates prior to productive recognition. Despite these mechanistic differences, both trajectories converge to bound conformations near the crystallographic pose, indicating that recognition is robust to the specific pathway taken.

**Figure 2.**
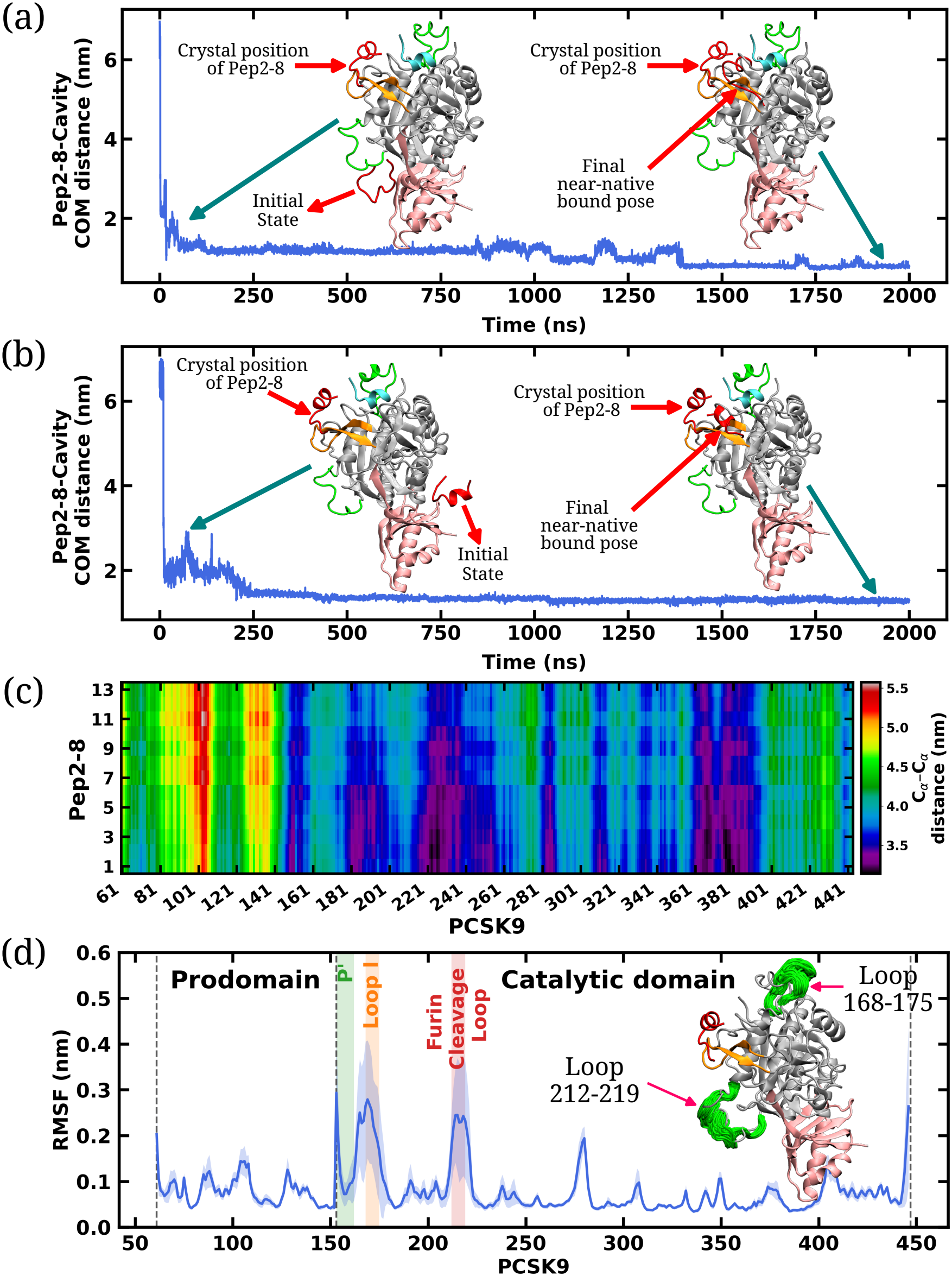
Spontaneous binding of Pep2-8 to PCSK9 and the conformational plasticity of the receptor. (a,b) Two representative unbiased binding trajectories, shown as the centre-of-mass distance between Pep2-8 and the binding cavity as a function of time. Snapshots show the initial, fully dissociated configuration and the final near-native bound pose, with the crystallographic position of Pep2-8 (PDB 4NMX) indicated for reference. Pep2-8 is shown in red, the PCSK9 catalytic domain in grey, the prodomain in pink, the orthosteric site in orange, the P′ helix in cyan, and Loop I and the furin-cleavage loop in green. (c) Residue-wise C*α*-C*α* distance map between the thirteen Pep2-8 residues and PCSK9 (residues 61-446). (d) Per-residue root-mean-square fluctuation (RMSF) of PCSK9, averaged over all 398 trajectories; the shaded band denotes the standard deviation across trajectories. Dashed lines mark the prodomain and catalytic-domain boundaries, and shaded bands mark the P′ helix (153-162), Loop I (168-175) and the furin-cleavage loop (212-219); the two loops, highlighted in green on the inset structure, dominate the flexibility of the protein.

Additional independent trajectories exhibit similar behavior, including transient visits to intermediate binding sites and occasional transitions among metastable encounter complexes.

Together, these observations indicate that Pep2-8 recognition does not follow a simple two-state binding process, but instead proceeds through a multistep pathway involving transient, partially bound intermediates.

To investigate whether receptor flexibility contributes to peptide recognition, we analyzed structural fluctuations of PCSK9 sampled during the binding trajectories. As shown in Figure 2 (d), substantial conformational variability is observed in two loop regions (residues 168-175 and 212-219) flanking the LDLR recognition interface, and root-mean-square fluctuation (RMSF) analysis identifies these loops as the dominant source of flexibility relative to the remainder of the protein scaffold. This flexibility profile is essentially invariant across the six macrostates identified below, in the unbound state and the bound complex alike (Figure S7). These loop motions generate partially open and reconfigured receptor conformations that appear to facilitate transient peptide capture and stabilization of encounter complexes.

Notably, these flexible regions participate directly in shaping the multiple metastable peptide-interaction modes identified in the subsequent Markov state model analysis, as we shall see in the following sections. This suggests that the intrinsic conformational plasticity of PCSK9 is not merely a passive property of the protein, but actively contributes to recognition by gating access to alternative binding-competent states. Taken together, these findings support a model in which Pep2-8 binding is coupled to conformational selection and induced stabilization of receptor substates, rather than rigid docking onto a single, preformed interface.

### GPT-Augmented Trajectories Deliver the Sampling Required for a Validated Kinetic Model

To resolve the metastable intermediates and the pathways that connect them, we followed the workflow summarised in Figure 3. The underlying simulation data were not a single set of long runs but the product of an iterative, adaptive campaign. Unbiased binding simulations launched from fully dissociated peptide configurations were clustered on protein-peptide contact matrices; representative bound and intermediate poses then seeded auxiliary high-temperature state-discovery simulations, and configurations harvested from these were used in turn to seed further equilibrium simulations at 300 K, improving connectivity between metastable states. Iterating this cycle produced 398 trajectories and an aggregate of 191 *µ*s of sampling, which is the input to everything that follows. The full protocol is given in the Methods section.

**Figure 3.**
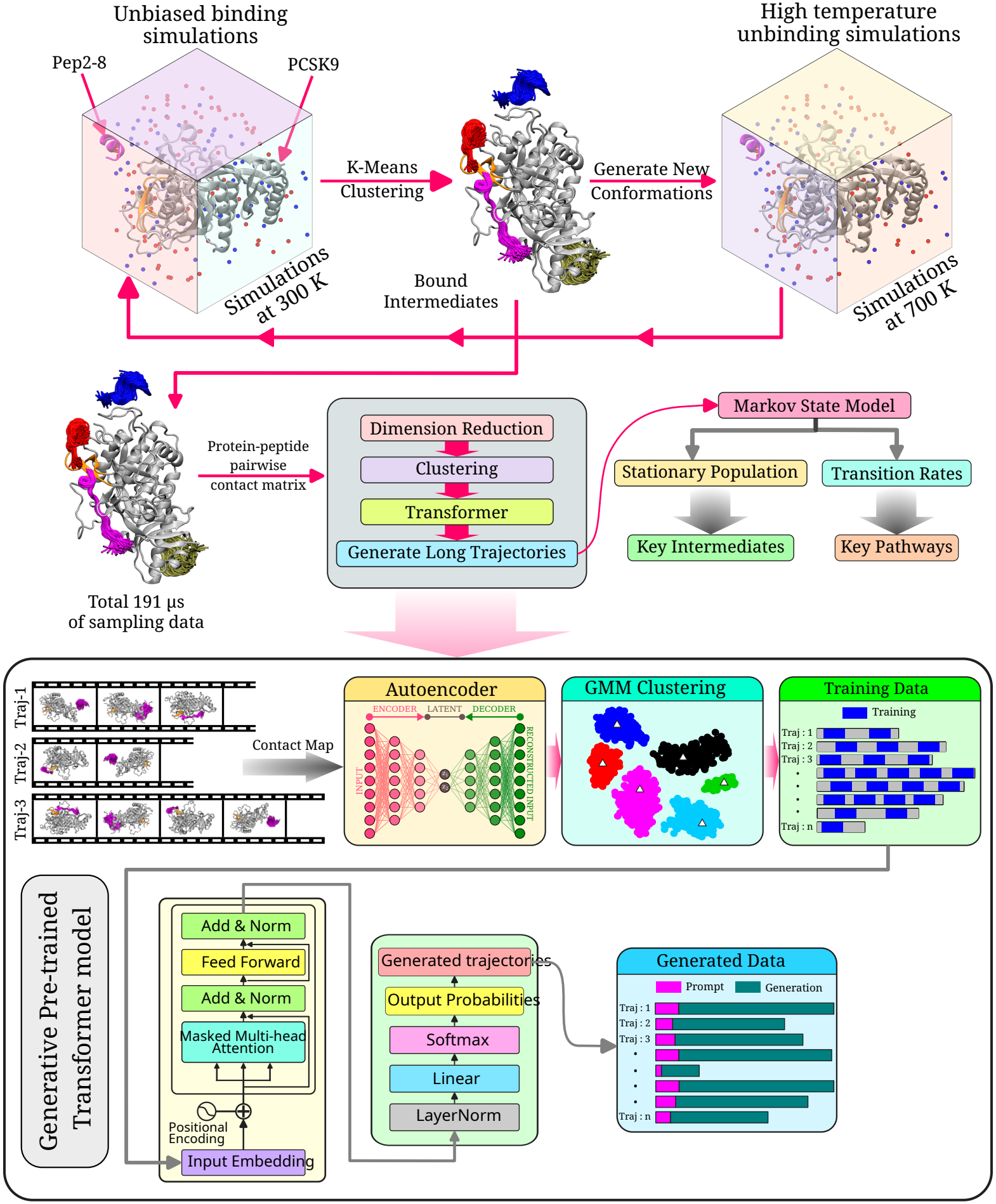
Workflow for GPT-augmented Markov state modelling of Pep2-8 association with PCSK9. Unbiased all-atom trajectories of varying length, initiated from dissociated configurations, are projected onto a two-dimensional latent space by an autoencoder trained on interatomic contact features. Gaussian-mixture clustering of the latent coordinates assigns each frame to a discrete state, converting every trajectory into a sequence of state labels. These label sequences are split into training segments; short prompts drawn from the trajectories then seed the generation of extended synthetic sequences. Architecture of the decoder-only transformer used for generation. Generation operates entirely within the discrete state alphabet, so the synthetic trajectories carry kinetic information without representing new atomic configurations.

We first built a Markov state model directly from these simulations. Each frame was represented by a residue-wise protein-peptide contact vector and compressed onto a two-dimensional latent space by a nonlinear autoencoder, on which we constructed the free-energy surface of Pep2-8 binding (Figure 4(a)). The surface shows several distinct basins, ranging from a deep, compact minimum to a broad, shallow region. Clustering the latent coordinates with a Gaussian mixture model partitioned this landscape into six macrostates (Figure 4(b)), a number supported by the gradient of the Bayesian information criterion (Figure S1). Every trajectory thereby became a sequence of labels drawn from a six-letter alphabet, and a standard Markov state model was estimated from these sequences.

**Figure 4:**
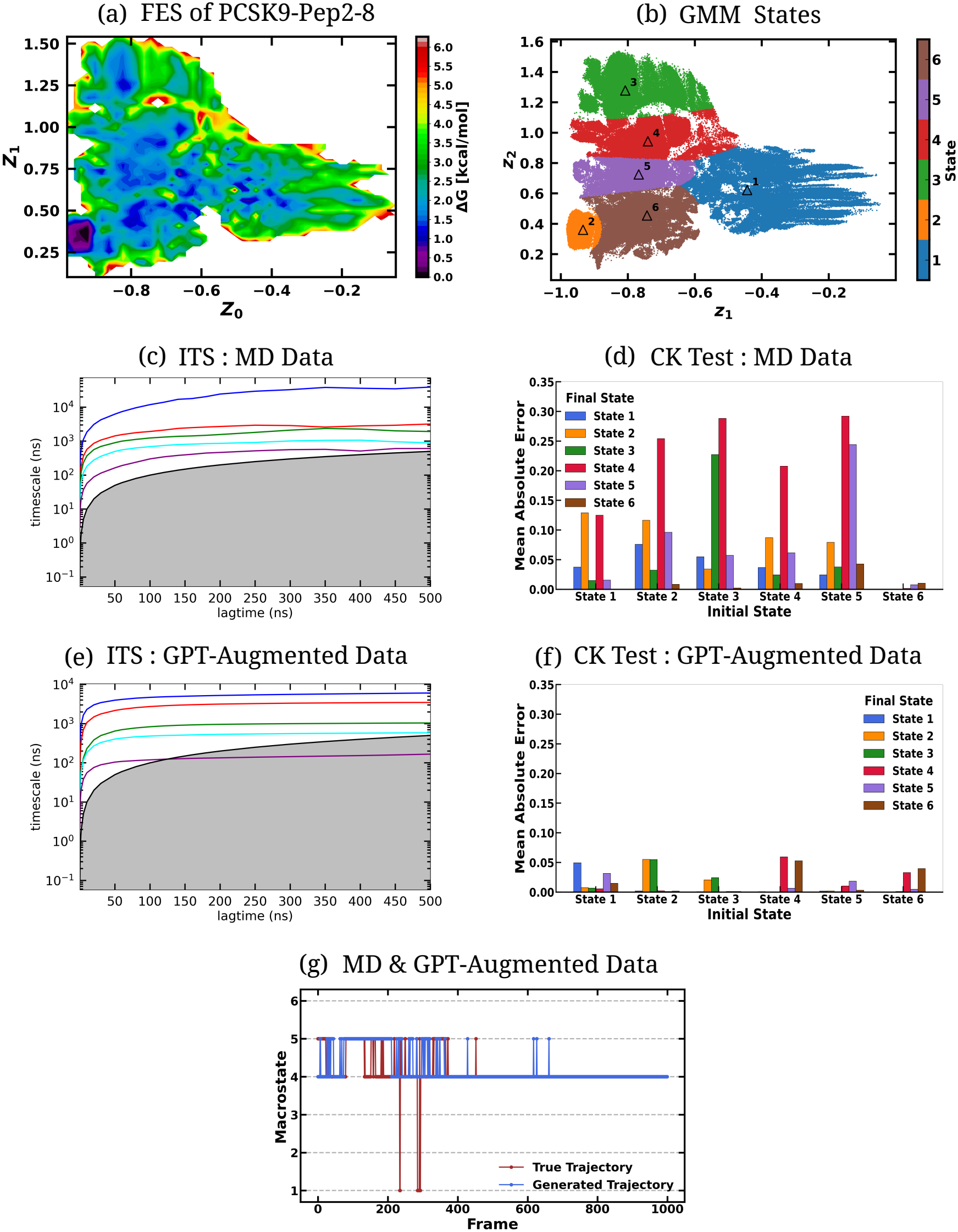
A Markov state model estimated directly from the simulations does not converge, whereas one built from generative-AI-augmented statistics does. (a) Free-energy surface of Pep2-8 binding in the two-dimensional autoencoder latent space. (b) The six Gaussian-mixture macrostates obtained from this space; triangles mark the cluster centres. (c) Implied timescales of the Markov state model estimated from the simulated trajectories; the timescales rise with lag time over the whole accessible range and level off only at the longest lags. (d) Chapman-Kolmogorov test for the same model at a lag time of 150 ns. Bars give the mean absolute error between the probability of reaching each final state estimated directly from the data and the corresponding probability obtained by propagating the model, grouped by initial state and coloured by final state; a Markovian model would place every bar at zero. Errors approach 0.3 for several initial states, with transitions into state 4 the worst described. (e) Implied timescales of the model built from the GPT-augmented state sequences, which converge rapidly and remain flat to 500 ns, allowing a threefold shorter lag time of 50 ns. (f) Chapman-Kolmogorov test for the augmented model at 50 ns, plotted on the same vertical scale as (d); every bar falls below 0.06, an approximately fivefold reduction, and the transitions into state 4 are now among the best described. (g) A representative simulated and generated macrostate trajectory, showing that the two visit the same states and interconvert on comparable timescales. The dependence of model accuracy on context length, together with the remaining architecture ablations, is given in Figures S2-S5.

However, we found that an MSM built in this regular fashion did not converge. The implied timescales (ITS) continued to rise with lag time over the entire accessible range and levelled off only at the longest lags (Figure 4(c)), so that a lag time of 150 ns had to be adopted. We tested whether the model was Markovian at that lag using a Chapman-Kolmogorov (CK) test, which compares the probability of ending in each final state after *n* lag times as estimated directly from the trajectories with the same probability obtained by propagating the model *n* steps. Figure 4(d) reports the mean absolute error (MAE) between the two, grouped by initial state, with one coloured bar per final state; for a model that is Markovian at the chosen lag, every bar should approach zero. They do not. The error reaches approximately 0.3 for several initial states, and the transitions into state 4 are the worst described in the network. A six-state description that is well resolved thermodynamically therefore fails as a kinetic model.

We next considered what might underlie this failure. It seemed unlikely that the simulations had simply missed relevant states: all six macrostates are visited, and the free-energy surface is well converged, so the shortfall is not one of access to the relevant regions of configuration space. We reasoned instead that the difficulty lay in how often these states are entered and left, that is, in the number of recorded *transitions* between them available to the estimator. The states that matter most are precisely the sparsely populated and short-lived ones, and these are visited often enough to be identified but not often enough to be counted. This is a limitation of the length of the individual trajectories rather than of their number: additional runs of comparable duration would add transition counts without extending the lag time at which the transition matrix can be estimated.

We therefore chose to augment the observed transition statistics rather than to acquire more simulation. A discretised trajectory is a sequence of symbols in a six-letter alphabet, and sequences of this kind can be learned and extended by an autoregressive language model, an approach we have recently established for the kinetic sequences of physicochemical states.^50^ A decoder-only transformer (Figure 3) was trained on the state sequences of the full 191 *µ*s dataset, using a trajectory-level split into training, validation and test sets, and was then used to continue short prompts drawn from individual trajectories, generating long synthetic state sequences. Because generation is confined to the alphabet of states already discovered by the simulations, it introduces no new conformations and no new free energies; what it supplies is a far denser record of the same state-to-state transitions. The architecture, training protocol and generation procedure are described in the Methods section.

How faithfully those statistics are reproduced depends on how much dynamical history the model is allowed to see, and we found this to be the decisive variable. Evaluated on held-out trajectories, a context of a single preceding state, which is formally a first-order Markov chain in the same alphabet, reproduces the true sequences poorly; prediction accuracy then improves systematically as the context is lengthened, saturating at 256 states, or 25.6 ns of dynamical history (Figure S2). The discretised process therefore carries memory far beyond a single step, which is the same conclusion the failed CK test reaches by a different route, and a model that captures that memory reproduces the one-step transition statistics of held-out simulations essentially exactly. The remaining architectural choices, by contrast, prove immaterial: varying the embedding dimension, the number of attention heads and the transformer depth changes the prediction error only marginally once the context is long enough (Figures S3-S5 and Supplementary Results, Section S2). The generated sequences are, in this sense, an extension of the observed kinetics rather than a model of them.

An MSM constructed from the augmented statistics was then found to satisfy the standard validation criteria. The implied timescales now converge rapidly and remain flat up to 500 ns (Figure 4(e)), permitting a lag time of 50 ns, three times shorter than the standard model required. At that lag the CK test is satisfied for every initial state: plotted on the same vertical scale as Figure 4(d), every bar in Figure 4(f) falls below 0.06, an approximately fivefold reduction in error, and the transitions into state 4 that the standard model described worst are now among the best described. Generated and simulated trajectories visit the same metastable states and interconvert on comparable timescales (Figure 4(g)). The sparsely populated, short-lived intermediates on which the conventional model failed, and through which, as the following section shows, binding predominantly proceeds, are therefore described by a kinetic model that can be validated. This model forms the basis of the mechanistic analysis presented below.

### Mechanistic Picture of Pep2-8 Recognition

With a validated MSM in hand, we applied transition path theory (TPT) to resolve how Pep2-8 reaches its bound pose. To define the end states, we computed, for each macrostate, the state-averaged C*α*-C*α* distances between all peptide and protein residues and took the shortest of these as a measure of peptide-protein proximity. State 2 showed the closest approach (0.47 nm) and was assigned as the bound state, whereas state 5 showed the largest separation (4.19 nm) and was assigned as the unbound state (Figure S6). The remaining states lie between these limits and represent partially associated intermediates.

The net reactive flux from state 5 (unbound) to state 2 (native bound) (Figure 5 (a)) shows that binding does not follow a single route. Flux leaving the unbound state branches through several intermediates, chiefly states 6, 1 and 4, before reconverging on the bound state. The largest flux in the network corresponds to the final step from state 6 into state 2, indicating that state 6 acts as a funnel that collects flux from several upstream branches and channels it into the bound complex.

**Figure 5.**
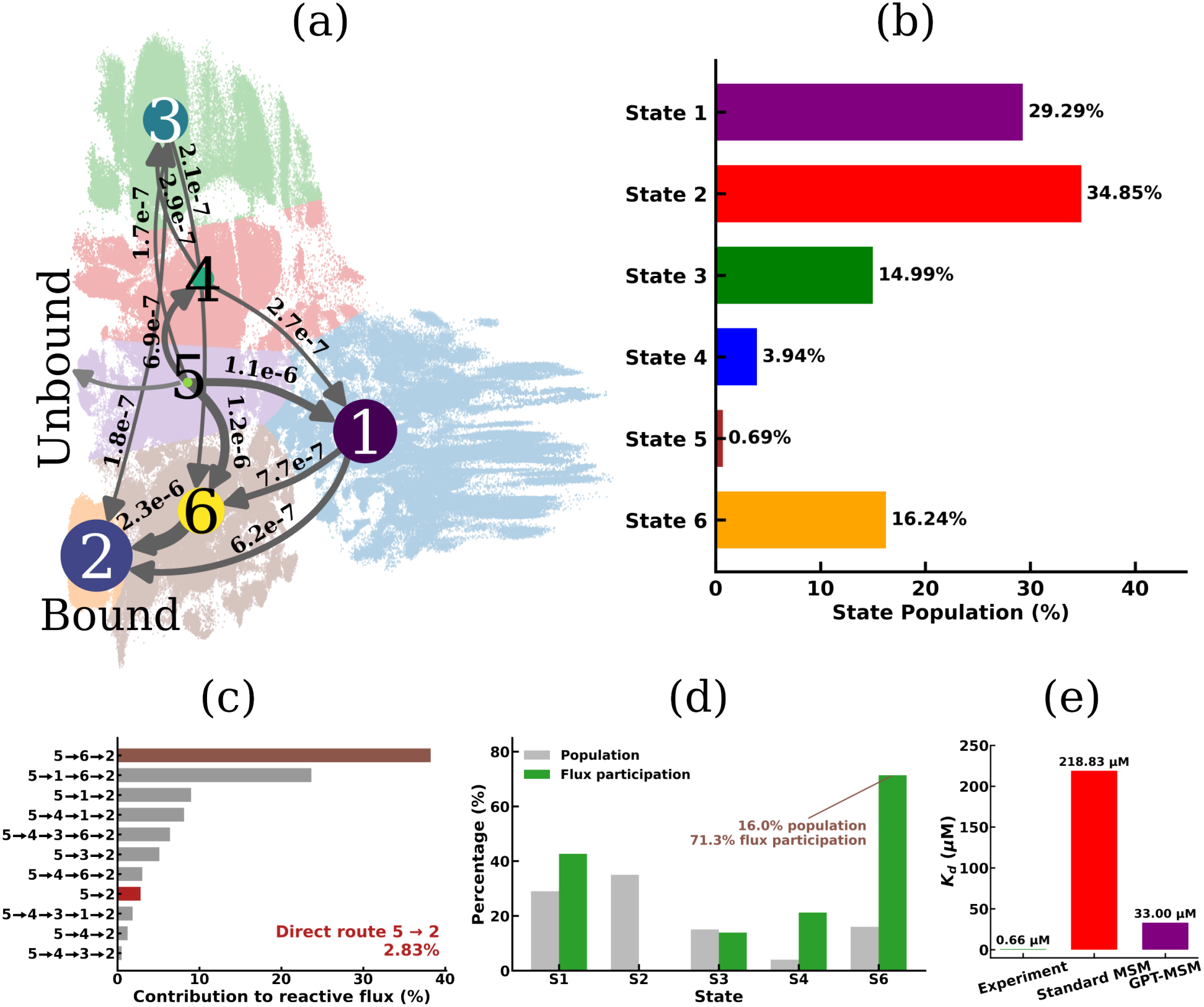
Transition path theory analysis of Pep2-8 binding from state 5 (unbound) to state 2 (native bound). (a) Net reactive-flux network overlaid on the GMM states; arrows show net fluxes between states. (b) Stationary population of each state. (c) Contribution of each pathway to the total reactive flux; the dominant route passes through state 6 (5→6→2, 38.2%), and the direct route (5→2) carries only 2.8%. (d) Population vs flux participation of each intermediate; state 6 holds 16.2% of the population but takes part in 71.3% of the reactive flux. (e) Binding affinity (K_*d*_) from experiment, a standard MSM and GPT-MSM.

Decomposing the reactive flux into individual pathways (Figure 5 (c)) makes this gating role explicit. The dominant pathway, 5→6→2, carries 38.2% of the total flux, whereas the direct transition 5→2 contributes only 2.8%, more than an order of magnitude less. Binding therefore proceeds predominantly through intermediates rather than by direct docking. Strikingly, the mechanistic importance of an intermediate is not set by its equilibrium population (Figure 5 (b,d)). State 6 holds only 16% of the population yet participates in 71% of the reactive flux, and the sparsely populated state 4 likewise takes part in a disproportionate share of binding events. In contrast, state 3 contributes to the flux roughly in proportion to its population. Equilibrium populations alone would therefore underestimate the role of minor states such as 6 and 4 and would fail to identify state 6 as the principal gateway to the bound complex.

Finally, to assess the thermodynamic accuracy of the model, we estimated the dissociation constant (*K*_*d*_) from the stationary populations of the bound and unbound states and compared it with experiment (Figure 5 (e)). The standard MSM built directly from the simulation data yielded a *K*_*d*_ of 218.83 *µ*M, more than two orders of magnitude weaker than the experimental value of 0.66 *µ*M^26^. The GPT-MSM gave a *K*_*d*_ of 33.00 *µ*M, bringing the estimate roughly 6.6-fold closer to experiment. Although a difference remains, which may reflect force-field limitations or the coarse state definitions, the improved agreement shows that augmenting the transition statistics with generated trajectories improves not only the kinetic consistency of the model but also its description of binding thermodynamics.

### Pep2-8 occupies four distinct surfaces on PCSK9

Applying the interaction analysis to the six GMM macrostates reveals that Pep2-8 does not associate with PCSK9 through a single binding mode. Instead, the peptide samples four distinct protein surfaces, each characterized by a different spatial footprint and interaction pattern (Figure 6 and 7). These binding modes differ not only in their location on PCSK9 but also in the extent and specificity of the interactions they establish, suggesting that the peptide explores multiple interaction sites beyond its crystallographically resolved binding interface.

**Figure 6.**
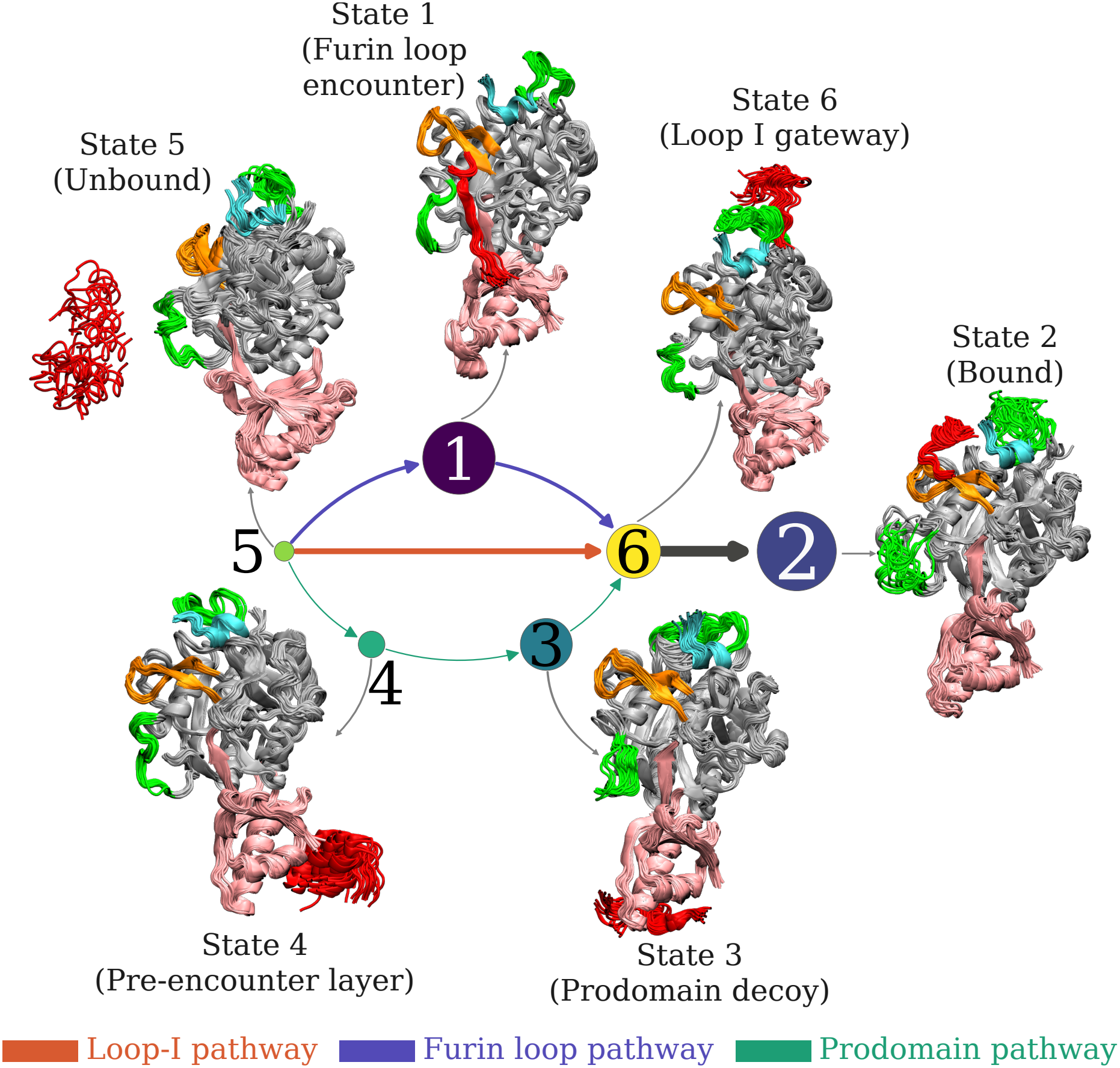
Centre, transition-path-theory (TPT) flux network across the six MSM macrostates, with the unbound state (5) as the source and the bound state (2) as the sink. Node areas are proportional to stationary populations. Three principal reactive pathways are highlighted: the Loop-I route, 5 → 6 → 2 (orange; 38.2% of reactive flux); the furin-loop route, 5 → 1 → 6 → 2 (purple; 23.7%); and the prodomain route, 5 → 4 → 3 → 6 → 2 (teal; 6.4%). Together, these pathways account for 68.3% of the total reactive flux. The shared 6 → 2 transition is shown in dark grey. Across all eleven pathways in the decomposition, 71.3% of the reactive flux passes through state 6, the Loop-I gateway, whereas the remaining 28.7% reaches the bound state without passing through it. Structural ensembles sampled from the trajectories of each macrostate are shown alongside. Pep2-8 is shown in red, the PCSK9 catalytic domain in grey, and the prodomain in pink. The EGF(A)-binding site is highlighted in orange, the P′ helix in cyan, and Loop I and the furin-cleavage loop in green. State 5 represents the unbound ensemble, state 1 the furin-loop encounter complex, state 4 the pre-encounter layer, state 3 the prodomain decoy site, state 6 the Loop-I gateway, and state 2 the bound state.

**Figure 7:**
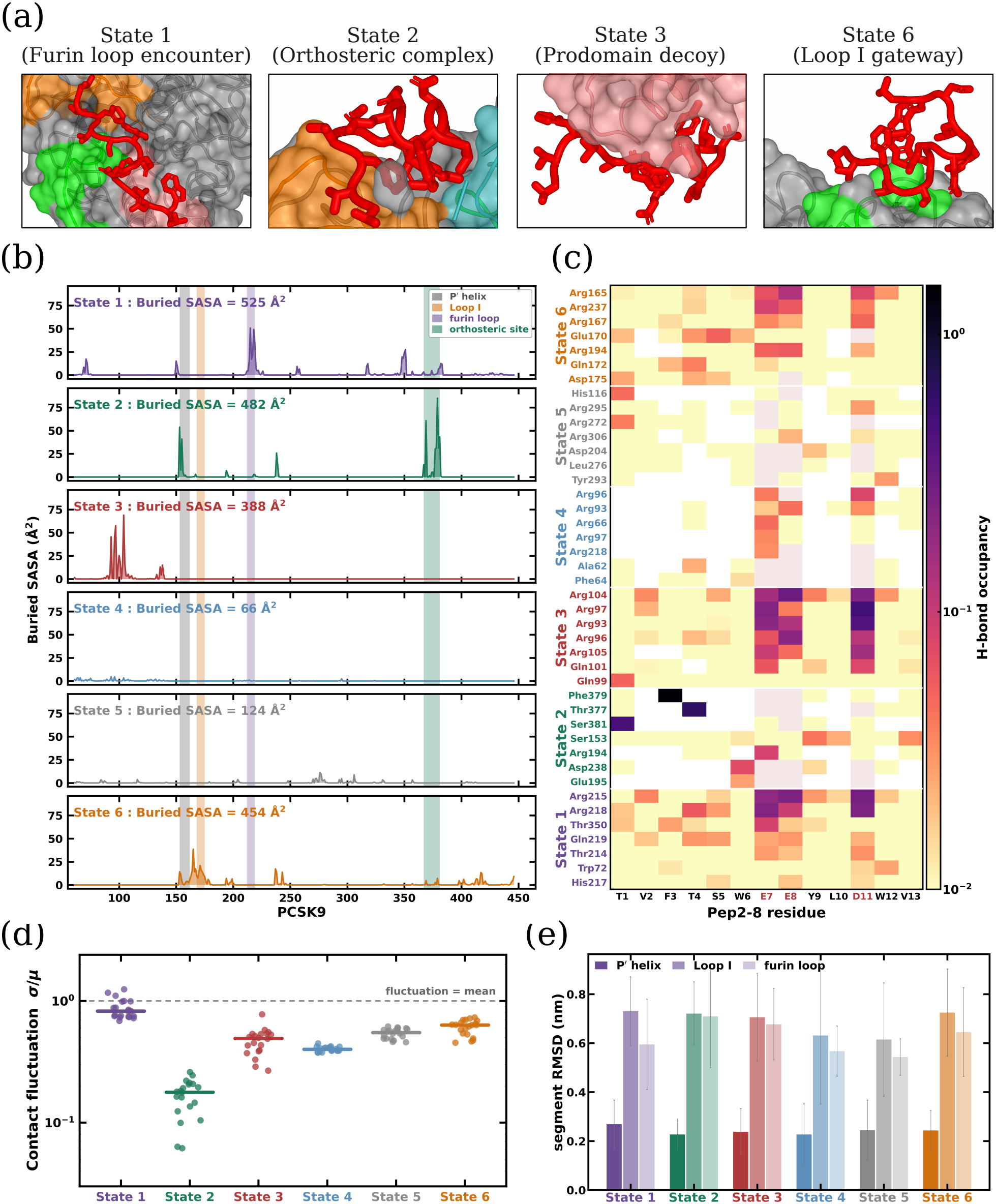
**(a)** Close-up views of the Pep2-8 binding pose (red sticks) in four representative macrostates, shown against the PCSK9 molecular surface. The EGF(A)-binding/orthosteric site is highlighted in orange, Loop I in green, and the P′ helix in cyan. **(b)** Per-residue buried SASA on the PCSK9 side of the interface. Shaded bands denote the P′ helix (residues 153-162, grey), Loop I (168-175, orange), the furin-cleavage loop (212-219, purple), and the orthosteric site (367-381, green). **(c)** Hydrogen-bond occupancy between PCSK9 residues (rows, grouped by macrostate) and the thirteen Pep2-8 residues (columns), displayed on a logarithmic colour scale. For each macrostate, the seven PCSK9 residues with the highest total occupancy are shown; occupancy is summed over all heavy-atom donor-acceptor pairs in both donor directions, so values may exceed unity. **(d)** Relative fluctuation *σ/µ* of the minimum heavy-atom distance between PCSK9 and Pep2-8, computed for the twenty PCSK9 residues closest to the peptide in each macrostate. Each point represents one residue, the horizontal bar indicates the median, and the dashed line marks *σ/µ* = 1, where the fluctuation equals the mean. **(e)** Per-residue heavy-atom RMSD of the P′ helix, Loop I, and the furin-cleavage loop relative to the energy-minimised complex, computed after least-squares fitting on the PCSK9 backbone. Bars represent the mean over residues within each segment of the time-averaged per-residue RMSD, and error bars indicate the standard deviation across residues in that segment.

The extent of the buried interface provides an initial distinction between these binding modes. States 1, 2, 6 and 3 bury 525, 482, 454 and 388 Å^2^, respectively, all comparable to the ~400 Å^2^ contact area reported for the Pep2-8 crystal structure^26^. In contrast, states 4 and 5 bury only 66 and 124 Å^2^, respectively, with the buried area distributed across small, discontinuous regions of the prodomain face (Figure 7(b)). These observations distinguish four substantially engaged peptide-protein interfaces from two states lacking a well-defined interface. We therefore focus on the four interfacial states below.

#### State 2 recapitulates the crystallographic interface

The peptide footprint is predominantly confined to the orthosteric region spanning residues 367-381, with Phe379 emerging as a major contributor to the buried interface. Additional contacts involve neighbouring residues within the *β*13-*β*14 region, together with a significant contribution from Ser153 and Pro155 at the N-terminal end of the P′ helix, consistent with the previously reported EGF(A) interface.^15,51^ The hydrogen-bond map further confirms that this is a backbone-mediated, *β*-sheet-like interface rather than an electrostatically driven association. Consistently, State 2 displays the lowest contact fluctuation among all macrostates, with a median *σ/µ* of 0.18 (Figure 7(d)), indicating a highly ordered and persistent interface. Thus, State 2 reproduces the crystallographically observed binding mode^26^, providing an important validation of the simulated ensemble against experiment.

#### State 6 occupies loop I

In contrast to the orthosteric binding mode, the peptide footprint in State 6 is centred on loop I (residues 168-175), extending across the interface between this flexible segment and the catalytic domain. Loop I is poorly resolved or absent in the available PCSK9 crystal structures, and its mobility has long been recognised as a feature of this face of the catalytic domain^52–54^. Notably, interactions with the P′ helix are restricted to its N-terminal residues, while the helix itself retains a segment RMSD of 0.24 nm, comparable to that observed in the unbound state (Figure 7(e)). This suggests that the peptide preferentially engages the mobile loop immediately adjacent to it, without substantially perturbing the P′ helix.

#### State 1 engages the furin-cleavage loop

State 1 exhibits the largest buried interface among the sampled macrostates, with the dominant footprint centred on the furin-cleavage loop (residues 212-219), encompassing the functionally important RFHR↓218 motif. This motif is the site at which furin and PC5/6A cleave circulating PCSK9 between Arg218 and Gln219, releasing an N-terminally truncated form that is substantially less able to promote LDLR degradation; the loop therefore constitutes the principal route of proteolytic inactivation of plasma PCSK9.^55,56^ Consistent with this role, substitutions within the loop, including R215H, F216L and R218S, render PCSK9 resistant to cleavage and are associated with familial hypercholesterolaemia.^57^ Additional contacts extend towards the Leu348-Thr350 region and the Trp72/Pro71 region. Unlike the backbone-mediated interactions observed in State 2, the interface here is predominantly electrostatic, with the positively charged Arg215 and Arg218 side chains engaging the acidic residues E7, E8 and D11 of Pep2-8. These interactions, however, are considerably less persistent: the strongest residue pairs (Arg215–Asp11, Arg218–Asp11, Arg215–Glu8, Arg218–Glu7) reach occupancies of only 0.23-0.26. Backbone hydrogen bonds are observed (e.g., Ala151 O and Arg218 O with Thr1 and Thr4, respectively), but their occupancies are low (≤ 0.05), and no persistent *β*-sheet-like pairing, such as that observed in State 2, is formed. Consistent with this transient interaction pattern, State 1 exhibits the highest contact fluctuation in the ensemble, with a median *σ/µ* of 0.82. Thus, despite forming an extensive interface, this state represents a considerably more dynamic and less structurally ordered association than the crystallographic binding mode.

#### State 3 binds the prodomain basic patch

The peptide occupies a distinct surface on the prodomain in State 3, with its footprint concentrated around the cluster of positively charged arginine residues spanning the 93-105 region. This surface corresponds to the heparan-sulfate proteoglycan capture site of PCSK9^58^, located on the face opposite to the LDLR-binding interface. The interaction is highly localized, with relatively little contribution from the remainder of the protein. Consistent with the chemical character of this surface, the hydrogen-bond network is dominated by interactions between the arginine-rich patch and the acidic peptide residues E7, E8 and D11. These interactions exhibit the highest non-backbone hydrogen-bond occupancies observed across the ensemble, highlighting the importance of electrostatic complementarity in stabilizing this binding mode.

Taken together, these results identify four distinct surfaces sampled by Pep2-8: the orthosteric site, loop I, the furin-cleavage loop and the prodomain basic patch. Three of these surfaces have independent functional annotation: the orthosteric site is the EGF(A) epitope engaged by the LDL receptor and by Pep2-8 itself,^15,26^ the furin-cleavage loop carries the RFHR↓218 motif through which circulating PCSK9 is proteolytically inactivated,^55,57^ and the prodomain basic patch is the surface through which heparan-sulfate proteoglycans present PCSK9 to the receptor^58^, suggesting that the peptide can engage regions of PCSK9 beyond its crystallographically established binding site.

Two further observations emerge across these binding modes. First, the P′ helix remains relatively rigid in all four states, with segment RMSD values between 0.22 and 0.27 nm, whereas loop I and the furin-cleavage loop exhibit substantially greater structural fluctuations (0.58-0.73 nm; Figure 7(e)). Notably, the two flexible regions engaged by Pep2-8 outside the orthosteric site are also regions that remain unresolved or disordered in PCSK9 crystal structures, whereas the relatively rigid P′ helix is not substantially displaced. Second, the peptide adopts distinct interaction strategies depending on the surface it encounters. The orthosteric interface is mediated predominantly by backbone interactions involving the N-terminal T1-S5 region of Pep2-8, whereas the three alternative binding modes rely primarily on electrostatic interactions between the acidic side chains E7, E8 and D11 and positively charged arginine residues on PCSK9. These differences highlight the structural and chemical diversity of the interactions underlying the multiple binding modes sampled by Pep2-8.

### Two primary routes carry the peptide onto PCSK9

Transition-path analysis reveals that the different binding surfaces are connected through eleven distinct routes (Figure 5(a)). The reactive flux can be classified primarily across three pathways, only one of which provides the dominant route to the orthosteric complex. The most probable pathway proceeds through State 6, whereas another reaches this intermediate through State 1. A third pathway instead directs the peptide towards the prodomain, away from the orthosteric binding site. These pathways provide a kinetic perspective on the binding landscape, revealing how initial surface recognition, intermediate association and conformational rearrangement contribute to binding.

#### Loop-I capture provides the dominant route to the orthosteric site

The dominant pathway to the orthosteric complex proceeds directly from the unbound state through State 6. Thus, the Loop-I gateway state is the principal path to the crystallographically observed complex. This raises an important question concerning the structural rearrangements required for the peptide to progress from this peripheral site to the orthosteric interface. One proposed mechanism of PCSK9 recognition involves displacement of the P′ helix to expose a cryptic binding groove. However, the conformational analysis provides no evidence for such a rearrangement along the dominant pathway. The P′ helix retains essentially the same conformation in the unbound, gateway and orthosteric-bound states, with no appreciable increase in its structural deviation upon peptide association (Figure 7(e)). Furthermore, the peptide remains on average ~1 nm from the P′ helix residues in State 6, making only weak, peripheral contacts with them rather than engaging the groove the helix occupies. Thus, progression towards the orthosteric site does not appear to require prior displacement or substantial destabilisation of the P′ helix. The conformationally flexible Loop I region establishes appreciable protein-peptide contact, however, the interaction remains comparatively diffuse, with multiple interchangeable contacts rather than a single persistent binding geometry (Figure 7(a,b)).

These observations suggest that the principal kinetic barrier to productive association is not the opening of a cryptic groove through P′-helix displacement. Rather, it involves capturing the peptide at a peripheral surface and subsequently guiding it towards the orthosteric site. State 6 therefore represents a dynamic gateway through which the peptide can progress towards the final binding configuration, without requiring a major conformational rearrangement of the P′ helix.

#### Furin-loop association provides an alternative entry into the Loop-I gateway

A second substantial pathway reaches the Loop-I gateway indirectly through State 1, which represents a prominent non-native encounter state and provides an alternative point of entry onto the catalytic face before the peptide progresses towards the orthosteric site.

The interaction in State 1 is particularly noteworthy because the furin-cleavage loop is both intrinsically flexible and functionally important. This region contains the RFHR↓218 cleavage motif, which is involved in the proteolytic inactivation of circulating PCSK9 by furin and PC5/6A^55,56^. It also includes Arg215, whose substitution in the R215H variant is associated with hypercholesterolaemia^57,59^. Thus, the peptide transiently associates with a region that has an independent role in regulating PCSK9 function.

Despite exhibiting the largest total buried surface area among the six macrostates, State 1 is the least structurally ordered of the peptide-associated states. The buried interface spans a broad region of the catalytic face, with no single residue dominating the interaction. The hydrogen-bond network is primarily mediated by arginine–carboxylate interactions, with E7, E8 and D11 contributing approximately half of the total occupancy, mainly through Arg215 and Arg218. Additional, weaker contributions arise from polar and backbone contacts, including Thr350-Glu7 (Figure 7(a,b,c)). Importantly, peptide association does not stabilise the furin-cleavage loop. Its conformational deviations are comparable across all six macrostates, and the modest differences observed do not support conformational selection. State 1 therefore appears to represent a transient, nonspecific encounter intermediate rather than a structurally organised precursor to the final complex.

### Why a faithful mimic binds weakly: Competing interactions limit productive binding

The two pathways described above both deliver the peptide onto the catalytic face and ultimately into the orthosteric complex. They do not, however, account for the whole of the reactive flux, nor do they explain why a peptide that reproduces the EGF(A) epitope so faithfully binds only with micromolar affinity. To address this, we now turn to the remaining principal route, which terminates away from the inhibitory site, and examine how association at this alternative surface competes with productive binding.

In contrast to the two pathways involving the catalytic face, the third route directs Pep2-8 towards the opposite side of PCSK9, where it associates with the basic patch of the prodomain. This pathway provides an alternative destination for the peptide, spatially separated from the orthosteric binding site. The transition from State 4 to State 3 illustrates the progression from an initial encounter to more substantial association with this surface. In State 4, the peptide is already oriented towards the prodomain but remains separated from the protein surface, with little appreciable burial of solvent-accessible area (Figure 7(b), Figure S6). State 4 therefore represents an approach configuration preceding the more extensive association observed in State 3.

Following association, the peptide remains localised around the arginine-rich region of the prodomain. However, unlike the orthosteric complex, this interaction does not establish a persistent, well-defined geometry. The relative positions of the peptide and protein fluctuate substantially, consistent with the interchangeable electrostatic contacts that characterise this association (Figure 7). Importantly, the prodomain capture site lies on the face opposite to the LDLR-binding interface and does not directly position Pep2-8 for orthosteric engagement. The peptide can therefore remain associated with PCSK9 without occupying the site required to interfere with LDLR recognition. This pathway represents a competing mode of association rather than a productive route towards the orthosteric complex.

The hydrogen-bond statistics further clarify the nature of this competing association. Averaged over the frames assigned to each macrostate, State 3 maintains 3.97 hydrogen bonds with the peptide at any instant, exceeding the orthosteric complex (2.95). Among the non-native states, its interactions are also the most persistent, with a mean donor-acceptor pair occupancy of 0.0032, approximately 2.5-fold and 3.6-fold higher than those of the furin-loop encounter (0.0013) and the Loop-I gateway (0.0009), respectively. Thus, the prodomain patch does not merely capture Pep2-8 transiently; it supports a relatively stable alternative association. The peptide is retained through a network of interchangeable electrostatic interactions, reflecting the same underlying chemistry observed at the other non-native surfaces. This alternative association has important consequences for the distribution of Pep2-8 across PCSK9. The acidic side chains that participate in orthosteric recognition can also engage Arg93, Arg96, Arg97, Arg104 and Arg105 within the prodomain patch, where they form an even more persistent interaction network. Consequently, the peptide can remain associated with PCSK9 without occupying the surface required to interfere with LDLR recognition. The prodomain pathway therefore acts as a competing thermodynamic sink, diverting a fraction of the peptide population away from the inhibitory binding site (Figure 8). More broadly, this competition highlights a limitation inherent to the sequence chemistry of Pep2-8: its short, acidic sequence has limited capacity to discriminate between the orthosteric site and other electrostatically favourable basic patches on PCSK9. The micromolar affinity of Pep2-8 may therefore reflect insufficient binding-site selectivity rather than a fundamentally weak orthosteric interface. Together, these observations suggest that improving affinity may require not only optimising orthosteric recognition but also reducing the electrostatic interactions that stabilise competing associations, particularly at the prodomain surface.

**Figure 8.**
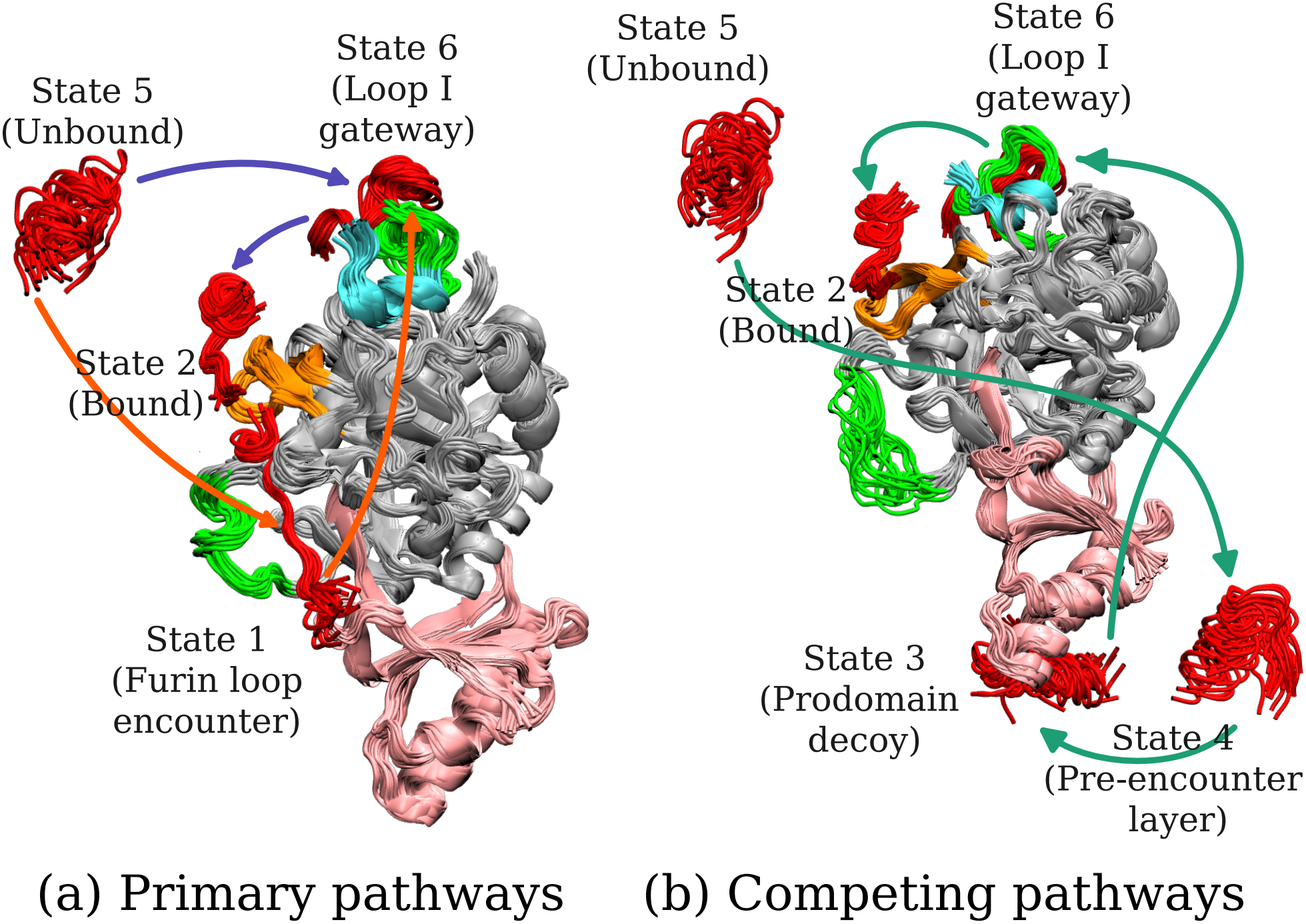
Structural view of the reactive pathways connecting the unbound ensemble (State 5) to the orthosteric complex (State 2). Each state is shown as an overlay of conformations sampled from the frames assigned to that macrostate; Pep2-8 is shown in red, the PCSK9 catalytic domain in grey, the prodomain in pink, the orthosteric (EGF(A)-binding) site in orange, the P′ helix in cyan, and Loop I and the furin-cleavage loop in green. (a) Primary pathways on the catalytic face. The Loop-I route (5→6→2; purple arrows) carries 38.2% of the total reactive flux, and the furin-loop route (5→1→6→2; orange arrows) carries a further 23.7%, joining the Loop-I route at State 6 before the shared 6→2 step. (b) Competing pathway via the prodomain. The peptide approaches the prodomain through the pre-encounter layer (State 4) and associates with the arginine-rich basic patch (State 3) before reaching the bound state through the Loop-I gateway (5→4→3→6→2; teal arrows; 6.4% of the reactive flux). Pathway fluxes are taken from the transition-path-theory decomposition in Figure 5.

## Conclusions

We have combined unbiased all-atom simulation with a transformer-augmented Markov state model to resolve how the phage-derived peptide Pep2-8 recognises PCSK9. The methodological problem we set out to solve is general: a Markov state model is valid only if the discretised dynamics are Markovian at the chosen lag time, but the lag is bounded above by the length of the individual trajectories, and the states that fail this test are often the sparsely populated, short-lived ones through which the mechanism actually runs. Our simulations reproduce this failure exactly. A conventional MSM built on the six-state decomposition did not pass the Chapman-Kolmogorov test at any accessible lag time, with errors concentrated on transitions into the least populated intermediates.

Training a decoder-only transformer on the discrete state sequences and estimating the model from the generated trajectories removes this obstacle. Implied timescales converge rapidly, a far shorter lag time becomes usable, and Chapman-Kolmogorov errors fall roughly five-fold, while the one-step transition statistics of the generated sequences match those of held-out simulations almost exactly. The improvement is not confined to kinetic consistency: the dissociation constant estimated from the augmented model moves substantially closer to the experimental value. Ablation of the context window shows why this works. A single-state context, which is a first-order Markov chain in the same alphabet, performs poorly, and accuracy improves systematically as the context is extended, demonstrating that the projected process carries memory far beyond one step. because generation operates entirely within the state alphabet derived from the trajectories, the procedure introduces no new configurations and no new free energies; every structure we report comes from the underlying molecular dynamics.

Applied to Pep2-8, the validated model yields a mechanism that no static structure reports. The bound macrostate reproduces the crystallographic epitope contact by contact and in buried area, confirming that the peptide’s mimicry of EGF-A survives in solution and that the orthosteric interface is not itself defective. The committed step, however, does not occur there. Most of the reactive flux reaches the bound complex through a peripheral gateway formed against Loop I and its N-terminal shoulder, roughly 2 nm from the orthosteric site, and this gateway does not require the P′ helix to vacate its groove: the helix is among the most rigid elements of the protein in every macrostate we sample, including the gateway state itself. Upstream of this gateway the peptide is held in a fuzzy, orientationally heterogeneous complex on the catalytic face, centred on the furin-cleavage loop that governs proteolytic inactivation of circulating PCSK9, and in a separate, charge-driven state on the prodomain surface used for heparan-sulfate capture. These non-native states bury areas comparable to the orthosteric complex but do so diffusely, and together they hold the majority of the ensemble.

This reframes the long-standing question of why a faithful structural mimic of the receptor epitope binds only micromolar. The limitation lies less in the quality of the orthosteric interface than in the peptide’s partitioning across competing surfaces that have nothing to do with LDLR recognition. The practical consequence for design is that optimising contacts within the binding site may yield less than expected while these alternative surfaces remain accessible; damping the generic electrostatic complementarity that drives them, or constraining the peptide so that fewer alternative poses are available, may be the more productive route. Two specific predictions follow and are directly testable: neutralising the prodomain arginine cluster, in particular Arg97 and Arg104, should reduce non-productive partitioning, and perturbing Loop I should affect the association rate without altering the structure of the bound complex.

Several limitations should be noted. The dissociation constant from the augmented model remains weaker than experiment, which may reflect force-field limitations or the coarseness of a six-state decomposition, and our conclusions regarding the P′ helix hold within the ensemble sampled here rather than excluding groove opening under all conditions or on longer timescales. The augmentation strategy itself, however, is not specific to this system: wherever the slowest relevant process approaches the length of the longest individual trajectory, learning the temporal memory of the discrete process offers a route to a validated kinetic model without further sampling.

## Methods

### Unbiased Binding Molecular Dynamics Simulations

The crystal structure of PCSK9(ΔCRD) bound to the phage-derived inhibitory peptide Pep2-8 (PDB ID: 4NMX; Figure 1B) was used as the starting model for all simulations. To investigate spontaneous peptide recognition, Pep2-8 was removed from the crystallographic binding site and placed away from the protein surface to generate unbiased binding trajectories.

PCSK9 was centered in a cubic simulation box with an edge length of 10 nm, maintaining a minimum protein-box distance of 12 Å. Pep2-8 was inserted near a box corner using the `insert-molecules` and `editconf` modules of GROMACS^60^ such that no initial peptide-protein contacts were present.

The system was solvated with 34,913 TIP3P water molecules and neutralized with 0.15 M NaCl, resulting in a total system size of 111,054 atoms.^61^ Simulations employed the AMBER99-ILDN force field with TIP3P water.^61,62^ Production simulations were performed in the NPT ensemble at 300 K using the Nosé-Hoover thermostat^63,64^ and at 1 bar using the Parrinello-Rahman barostat.^65^ A 1.2 nm cutoff was used for Lennard-Jones and short-range electrostatic interactions under the Verlet scheme, while long-range electrostatic interactions were treated using the particle mesh Ewald (PME) method.^66^ Covalent bonds involving hydrogen atoms were constrained using LINCS,^67^ and water geometry was maintained using SETTLE.^68^

Multiple independent simulations were initiated from distinct peptide placements and randomized initial velocities to generate diverse peptide recognition trajectories. Binding progress was monitored through the center-of-mass (COM) distance between Pep2-8 and the residues defining the native inhibitory site. Representative peptide-bound and intermediate conformations sampled from these simulations were subsequently clustered using *k*-means clustering and used to initiate high-temperature state-discovery simulations.

### High-Temperature State-Discovery Simulations

To enhance sampling of dissociation events and improve exploration of kinetically trapped peptide-bound configurations, auxiliary high-temperature simulations were performed at 700 K. These simulations were used as state-discovery trajectories rather than for direct thermodynamic interpretation.

Representative bound and intermediate conformations obtained from these unbiased simulations were first clustered into 10 representative states using peptide-protein C*α* contact matrices and *k*-means clustering. Cluster-center structures were subsequently used as starting configurations for high-temperature simulations of 500 ns each, yielding approximately 30 *µ*s of aggregate sampling.

Configurations harvested from these trajectories were then used to seed additional equilibrium simulations at 300 K, improving connectivity among metastable states and enhancing exploration of the peptide recognition landscape. This iterative workflow, combining unbiased simulations, state-discovery simulations, and clustering, is summarized schematically in Figure 3.

The final simulation dataset yielded an aggregate sampling of 191.31 *µ*s, with individual trajectory lengths ranging from approximately 200 ns to 2 *µ*s.

### Dimension reduction using Autoencoder

To describe peptide recognition using physically relevant collective variables, each trajectory frame was represented by a residue-wise protein-peptide contact vector defined using a 0.8 nm cutoff on the minimum heavy-atom distance between each protein residue and Pep2-8 (Figure 3). These high-dimensional contact features were subsequently projected onto a reduced latent representation using a nonlinear autoencoder.^69–73^ A symmetric autoencoder architecture was implemented using TensorFlow, consisting of hidden layers with 1024, 256, 64, and 16 neurons, followed by a two-dimensional latent bottleneck layer. Eighty percent of the dataset was used for training, while the remaining 20% was reserved for validation. The model was trained for 300 epochs using the Adam optimizer, mean squared error (MSE) loss, and ELU activation functions. Weight initialization employed the He-normal scheme for the hidden layers and Glorot uniform initialization for the output layer. Compared with linear dimensionality-reduction approaches, the nonlinear autoencoder representation was chosen to better capture slow collective motions and resolve metastable binding basins associated with peptide recognition dynamics.

### Gaussian mixture model-based state decomposition

To convert the continuous two-dimensional latent representation obtained from the autoencoder into a discrete set of conformational states, we applied Gaussian mixture modeling (GMM) with full covariance matrices, which accommodates anisotropic cluster geometries in latent space while preserving the underlying continuous density. Models containing 3-11 components were evaluated, each fit with three independent initializations, a maximum of 300 optimization iterations, and a fixed random seed to ensure reproducibility. The optimal number of components was selected from the change in Bayesian information criterion (BIC) between successive models, which identifies the point beyond which adding further components yields diminishing improvement in model quality. This analysis indicated that a six-component GMM provided the most parsimonious representation of the conformational landscape underlying Pep2-8 recognition by PCSK9 (Figure S1). Each trajectory frame was subsequently assigned to the Gaussian component with the highest posterior probability, with the mean of each component defining the corresponding state center. These GMM-derived discrete states formed the basis for subsequent construction of the kinetic model and analysis of the peptide-recognition dynamics.

### Dataset preparation and sequence generation by GPT

The molecular dynamics trajectories were first converted into discrete state trajectories using the six-state Gaussian mixture model (GMM) clustering scheme. Each trajectory was represented as a one-dimensional sequence of discrete state labels,

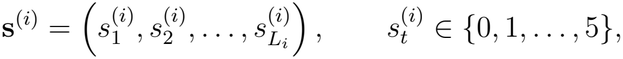

where *L*_*i*_ denotes the number of frames in trajectory *i*. The resulting dataset consisted of 398 trajectories, with trajectory lengths ranging from 2,000 to 20,000 frames. The six discrete states constituted the vocabulary of the autoregressive model, giving a vocabulary size of *V* = 6.

To prevent temporal correlations between frames from the same trajectory from appearing across different datasets, the trajectories were divided at the trajectory level rather than at the individual-frame level. The trajectories were randomly permuted using a fixed random seed (42) and divided into training, validation, and test subsets containing approximately 70%, 15%, and 15% of the trajectories, respectively. All frames belonging to an individual trajectory were assigned exclusively to one subset. The corresponding trajectory-level and frame-level indices were retained to ensure reproducibility and to verify that no frames were shared between the three subsets.

### Training sequence construction

The GPT model was trained using contiguous subsequences extracted from the training trajectories. A context length (block size) of *T* = 256 states was used. For each training example, an input sequence

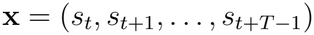

was paired with a target sequence shifted forward by one state,

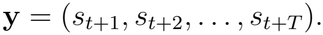

Thus, the model was trained to predict the next state at every position in the sequence based only on the preceding states available within the causal context.

Because the trajectories differed substantially in length, trajectories were sampled with probabilities proportional to the number of valid windows that they contained. For trajectory *i*, the sampling weight was defined as

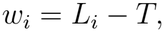

where *T* = 256. The probability of selecting trajectory *i* was therefore

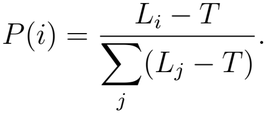

After selecting a trajectory, a valid starting position was sampled uniformly, and a contiguous sequence of 256 states was extracted. This sampling procedure accounts for differences in trajectory length by giving trajectories with more available sequence windows a proportionally greater probability of contributing training examples.

A mini-batch of 64 sequences was sampled at each optimization step. Each training sequence was extracted entirely from a single trajectory and therefore never crossed a trajectory boundary.

### GPT architecture and training

The discrete state sequences were modeled using an autoregressive GPT-style Transformer. Each of the six discrete states was mapped to a learnable embedding with dimensionality *d*_emb_ = 480. Learnable positional embeddings of the same dimensionality were used to encode the position of each state within the 256-state context window. The embedded state and positional representations were subsequently processed by eight Transformer blocks, each containing an eight-head self-attention mechanism followed by a feed-forward neural network. A dropout probability of 0.2 was used during training.

The self-attention mechanism was causal, ensuring that the representation at a given position could only attend to the current and preceding states. Consequently, information from future states within the input sequence could not be used to predict the current target. The output of the final Transformer block was passed through layer normalization and a linear projection to the six-dimensional state vocabulary, producing a probability distribution over the six possible states at every position. The model parameters were optimized using the AdamW optimizer with a learning rate of 10^−4^. Training was performed for 10,000 optimization iterations. The categorical cross-entropy loss was minimized,

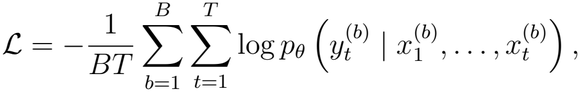

where *B* = 64 is the batch size and *T* = 256 is the context length.

Training and validation losses were evaluated every 10 optimization steps using independently sampled mini-batches. The model parameters corresponding to the lowest validation loss were retained as the final trained model.

### Generation of synthetic trajectories

Following training, the GPT model was used to generate synthetic discrete-state trajectories by autoregressive sampling. For each trajectory in the full dataset whose length exceeded the 256-state context window, the first 256 states of that trajectory were extracted and used as a fixed seed context. Trajectories that did not meet this minimum length requirement were excluded from generation.

Starting from each seed, new states were sampled one at a time in an autoregressive manner. At each step, the model computed a categorical probability distribution over the six possible states conditioned on the preceding context, and the next state was drawn stochastically from this distribution rather than selected deterministically. because the underlying self-attention mechanism is causal and operates over a fixed context length, only the most recent 256 states (whether from the original seed or previously generated) were used to condition each subsequent prediction, consistent with the context window used during training. Each newly sampled state was appended to the growing sequence, and this process was repeated iteratively to produce additional states.

For a given trajectory, generation was continued until a specified number of new states had been produced beyond the seed, defined as a length factor multiplied by the length of that trajectory and rounded down to the nearest whole number. The seed portion itself was discarded from the final output, so that each retained synthetic trajectory consisted exclusively of the newly generated states following the seed.

This procedure was repeated independently for ten values of the length factor: 0.02, 0.03, 0.05, 0.07, 1, 2, 3, 5, 7, and 10, corresponding to generated trajectory lengths ranging from a small fraction of the original simulation length to ten times the original length. This range was chosen to assess the consistency and stability of the model-generated conformational ensemble across a broad range of extrapolation depths, from short local extensions to substantially longer trajectories than any individual simulation in the training data. For computational efficiency, trajectories were processed in batches of up to 64 during generation, taking advantage of batched autoregressive sampling. For each length factor, the complete set of synthetic trajectories was aggregated across all seed trajectories and used for subsequent construction of Markov state models and comparison against the state populations and kinetics obtained from the original molecular dynamics data.

### GPT architecture ablation study

The sensitivity of the generative model to its architectural parameters was assessed by a systematic ablation in which the context length (block size), embedding dimension, number of attention heads and number of transformer layers were varied independently, with the remaining parameters held fixed. Performance was evaluated on the 61 held-out test trajectories using two measures: the mean temporal prediction error, which is the fraction of incorrectly predicted macrostates along the generated trajectory, and the mean state reconstruction error, computed from the row-normalised confusion matrix between the true and generated macrostate sequences.

Context length is the only parameter that matters materially. Increasing it from 2 to 256 states reduces the mean temporal error from 0.564 to 0.179 and the mean state error from 0.800 to 0.305, improvements of approximately 68% and 62% respectively, with no consistent gain beyond 256 states (Figure S2). Varying the embedding dimension, the number of attention heads and the transformer depth changes both measures only marginally over the ranges tested (Figures S3-S5). All results reported in this work use a context length of 256 states, an embedding dimension of 480, 8 attention heads and 8 transformer layers. The full ablation, including the numerical values underlying each figure, is presented in the Supplementary Results (Section S2 of the Supporting Information).

### Structural analysis of macrostates

All structural analyses were performed using the unbiased 300 K trajectories. Each frame was assigned to the GMM macrostate with the highest posterior probability, and frames assigned to the same macrostate were pooled across all trajectories. This yielded 385,942, 493,507, 170,724, 228,304, 263,829 and 370,567 frames for States 1-6, respectively. Unless specified otherwise, all structural quantities were averaged over the frames assigned to each macrostate. Residue numbering in the simulation topology was mapped to the crystallographic numbering of PDB 4NMX. Residues absent from the crystal structure (164-175 and 217-220), which were modelled during system preparation, were numbered according to the UniProt sequence (Q8NBP7). Terminal capping groups were excluded from all residue-level analyses. Four regions of PCSK9 were considered: the P′ helix (residues 153-162), Loop I (168-175), the furin-cleavage loop (212-219) and the orthosteric EGF(A)-binding site (367-381).

#### Root-mean-square fluctuation

Per-residue root-mean-square fluctuations (RMSFs) of PCSK9 were calculated independently for each of the 398 trajectories using `gmx rmsf`, on C*α* atoms, following least-squares alignment of each frame to the PCSK9 backbone of the energy-minimised complex. The RMSF profile shown in Figure 2 represents the mean across trajectories, with the shaded region indicating the corresponding standard deviation.

#### Per-residue RMSD

For each macrostate, the heavy-atom root-mean-square deviation (RMSD) of individual PCSK9 residues relative to the energy-minimised complex was calculated for every frame following least-squares alignment of the PCSK9 backbone. The mean, standard deviation and maximum RMSD were then determined over all frames assigned to each macrostate. For the P′ helix, Loop I and furin-cleavage loop (Figure 7(e)), segment-level RMSD values were calculated by averaging the time-averaged per-residue RMSDs over all residues within each segment. Error bars represent the standard deviation across residues within the corresponding segment.

#### Buried solvent-accessible surface area

Per-residue solvent-accessible surface areas (SASAs) of PCSK9 were calculated using `gmx sasa` with a probe radius of 0.14 nm. For each frame, SASA was evaluated both for PCSK9 alone, with Pep2-8 removed, and for the intact PCSK9-Pep2-8 complex. The buried surface area of each PCSK9 residue was defined as

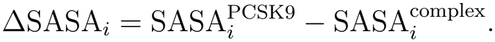

Residue-level values were averaged over the frames of each macrostate, and the total buried surface area was obtained by summing ΔSASA_*i*_ over all PCSK9 residues. Only contributions from the PCSK9 side of the interface were considered.

#### Minimum distance and contact fluctuations

For each frame, the minimum distance between the heavy atoms of each PCSK9 residue and all heavy atoms of Pep2-8 was calculated using `gmx mindist`. For each macrostate, the mean (*µ*_*i*_) and standard deviation (*σ*_*i*_) of this distance were determined for every PCSK9 residue across the assigned frames. Contact fluctuations were quantified using the coefficient of variation, *σ*_*i*_*/µ*_*i*_, for the 20 residues with the smallest mean distances in each macrostate. The median coefficient of variation across these residues was reported. Lower values indicate relatively persistent contacts, whereas values approaching unity reflect substantial fluctuations in residue-peptide proximity, consistent with contacts that repeatedly break and reform.

#### Hydrogen bonds

Hydrogen bonds between PCSK9 and Pep2-8 were identified using the `hbond` command in `CPPTRAJ`, with donor-acceptor distance and donor-hydrogen-acceptor angle cutoffs of 3.0 Å and 135^°^, respectively. The analysis was performed separately for PCSK9-to-peptide and peptide-to-PCSK9 hydrogen bonds. Only interactions involving N, O or S atoms as both donors and acceptors were retained. The occupancy of each donor-H… acceptor combination was defined as the fraction of frames within a macrostate in which the hydrogen bond was present. Residue-pair occupancies were calculated by summing the occupancies of all atom-level hydrogen-bond combinations between the corresponding residue pairs, considering both donor directions. Consequently, residue-pair occupancies can exceed unity when multiple hydrogen bonds occur simultaneously. The mean number of hydrogen bonds per frame was obtained by summing the occupancies of all observed atom-level combinations. The mean occupancy per donor-acceptor combination was calculated by dividing this sum by the number of distinct combinations observed at least once within the macrostate.

## Data availability

All data supporting the findings of this study are included within the manuscript and its Supporting Information. The simulation trajectories, the featurised and discretised state sequences used for training, and the trained model weights are available from the corresponding author on reasonable request.

## Code availability

The code for training the model and for sequence generation using GPT is available on GitHub at https://github.com/JMLab-tifrh/GPT_Kinetics.

## Author contributions

S.A. and B.R.D.: investigation and methodology. J.M.: conceptualization and writing of the original draft. S.A.: writing of the original draft. All authors reviewed and approved the final manuscript.

## Supporting Information

The Supporting Information (SI) provides supplemental figures (S1-S7) that support the main findings presented in the manuscript.

## Acknowledgments

We acknowledge support of the Department of Atomic Energy, Government of India, under Project Identification No. RTI 4007. We sincerely acknowledge Tata Institute of Fundamental Research Hyderabad, India for providing the support of computing resources. JM acknowledges Core Research grants provided by the Department of Science and Technology (DST) of India (CRG/2023/001426).

