## Supplemental information for "Peptide Recognition by PCSK9 Proceeds through a Peripheral Gateway rather than the Cryptic P′ Groove"

E-mail: jmondal@tifrh.res.in,+914020203091

### Gaussian-mixture decomposition of the latent space

The two-dimensional autoencoder latent space was discretised with a Gaussian mixture model using full covariance matrices. The number of components was selected from the gradient of the Bayesian information criterion, which identifies the point beyond which additional components yield diminishing improvement (Figure S1). A six-component decomposition was adopted throughout.

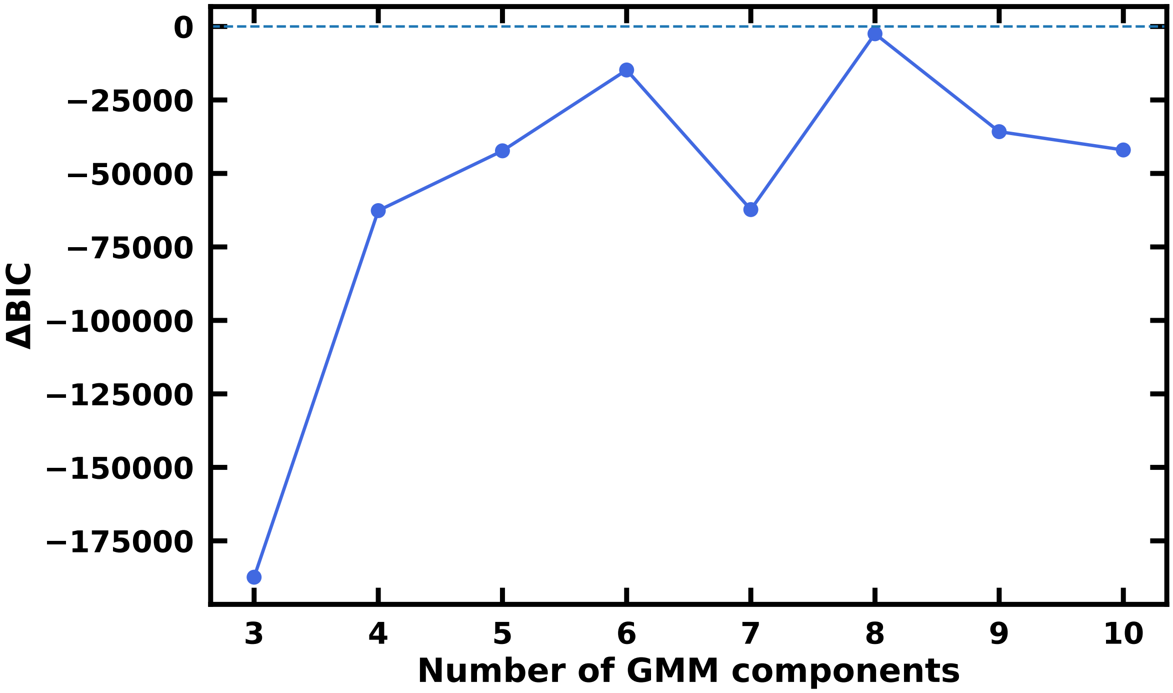


**Figure S1:** Gradient of the Bayesian information criterion (BIC) score as a function of the number of Gaussian-mixture components. The change in BIC between successive models identifies the point beyond which additional components yield diminishing improvement, supporting a six-component decomposition of the autoencoder latent space.

### Supplementary Results: generative-model architecture ablation

The architecture of the decoder-only transformer was selected by a systematic ablation in which the context length (block size), the embedding dimension, the number of self-attention heads and the number of transformer layers were varied independently, with the remaining parameters held fixed. All configurations were evaluated on the same 61 held-out test trajectories using two measures. The mean temporal prediction error is the fraction of incorrectly predicted macrostates along the generated trajectory. The mean state reconstruction error is computed from the row-normalised confusion matrix between the true and the generated macrostate sequences, and therefore reports how faithfully the overall distribution of states is reproduced rather than their order in time.

#### Context length

The context length determines how many preceding states the model may use when predicting the next one, and therefore how much dynamical history enters each prediction. Varying the block size from 2 to 1024 states (0.2–102.4 ns), with the embedding dimension fixed at 480, 8 attention heads and 8 transformer layers, produced by far the largest effect of any parameter examined (Figure S2). The mean temporal error decreased from 0.564 at a block size of 2 to 0.179 at a block size of 256, a reduction of approximately 68.3%, and the mean state error decreased over the same range from 0.800 to 0.305, a reduction of approximately 61.9%.

Beyond 256 states no consistent improvement was obtained in both measures simultaneously. A block size of 512 gave a marginally lower temporal error (0.168) but a higher state error (0.332), while a block size of 1024 gave a lower state error (0.259) but a higher temporal error (0.194). A context of 256 states was therefore adopted as the shortest window that captures the relevant dynamical history, avoiding the computational cost of substantially longer contexts.

The behaviour at the short-context limit is the result of principal interest. A context of a single preceding state is formally equivalent to a first-order Markov chain over the same six-state alphabet, and in that limit the model reproduces the held-out sequences poorly. The systematic improvement obtained purely by lengthening the conditioning window therefore establishes that the discretised state process carries memory well beyond one step, which is the same conclusion reached independently by the failure of the Chapman-Kolmogorov test for the Markov state model built directly from the simulated trajectories.

#### Embedding dimension

With the block size fixed at 256, 8 attention heads and 8 transformer layers, embedding dimensions from 64 to 1280 were examined (Figure S3). Increasing the dimension from 64 to 256 improved both measures, the temporal error falling from 0.258 to 0.176 and the state error from 0.471 to 0.294. Beyond 256 no systematic improvement was observed. The selected dimension of 480 gave a temporal error of 0.179 and a state error of 0.305, within approximately 0.1% of the lowest temporal error recorded across the whole range (0.178, at 960), while a dimension of 1280 gave a higher temporal error of 0.216. An embedding dimension of 480 was therefore adopted as a compact representation with near-minimal prediction error.

#### Number of attention heads

Varying the number of self-attention heads from 1 to 8, with the block size fixed at 256, an embedding dimension of 480 and 8 transformer layers, changed the temporal error only marginally: 0.180, 0.185, 0.201 and 0.179 for 1, 2, 4 and 8 heads respectively (Figure S4). The corresponding state errors were 0.285, 0.310, 0.294 and 0.305. The eight-head configuration gave the lowest temporal error, and although a single head gave the lowest state error, the difference in temporal error between one and eight heads was approximately 1%. Eight heads were adopted on the basis of the temporal prediction objective, with state reconstruction comparable to the best configuration tested.

#### Transformer depth

With the block size fixed at 256, an embedding dimension of 480 and 8 attention heads, the only substantial gain from depth came in moving from one layer to two: the temporal error fell from 0.233 to 0.160 and the state error from 0.396 to 0.286, reductions of approximately 31% and 28% (Figure S5). Beyond two layers both measures plateaued. The four-layer model gave 0.160 and 0.293, indistinguishable from two layers on temporal error, and the eight-layer model gave 0.179 and 0.305. The spread across the two-, four- and eight-layer models is 0.019 in temporal error and 0.020 in state error, an order of magnitude smaller than the 0.073 and 0.110 improvements obtained on going from one layer to two. A single transformer block is therefore insufficient to capture the conditional structure of the discrete state sequence, but performance is essentially insensitive to depth beyond two blocks.

#### Selected architecture

All results reported in the main text use a context length of 256 states, an embedding dimension of 480, 8 attention heads and 8 transformer layers. Of these, only the context length is a consequential choice; the ablation establishes that the remaining parameters may be varied over wide ranges with little effect, and in particular that a shallower model would perform comparably.

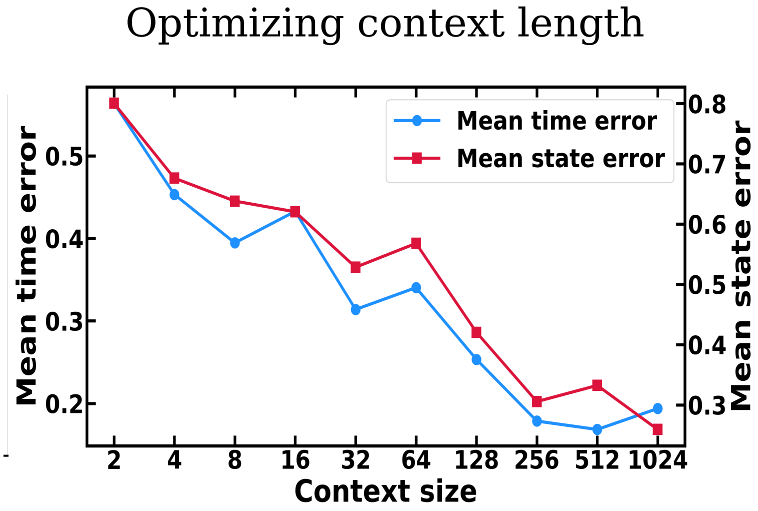


**Figure S2:** Dependence of generative-model accuracy on context length. Mean temporal prediction error (left axis) and mean state reconstruction error (right axis) of the generated trajectories, evaluated on the 61 held-out test trajectories, as a function of the transformer context size. A context of two states is formally a first-order Markov chain in the same six-letter alphabet and reproduces the held-out sequences poorly. Both errors fall systematically as the context is lengthened and saturate at 256 states, corresponding to 25.6 ns of dynamical history; beyond this point no consistent improvement is obtained in both measures simultaneously. The discretised state process therefore carries memory far beyond a single step, which is the origin of the Chapman-Kolmogorov failure of the Markov state model built directly from the simulations.

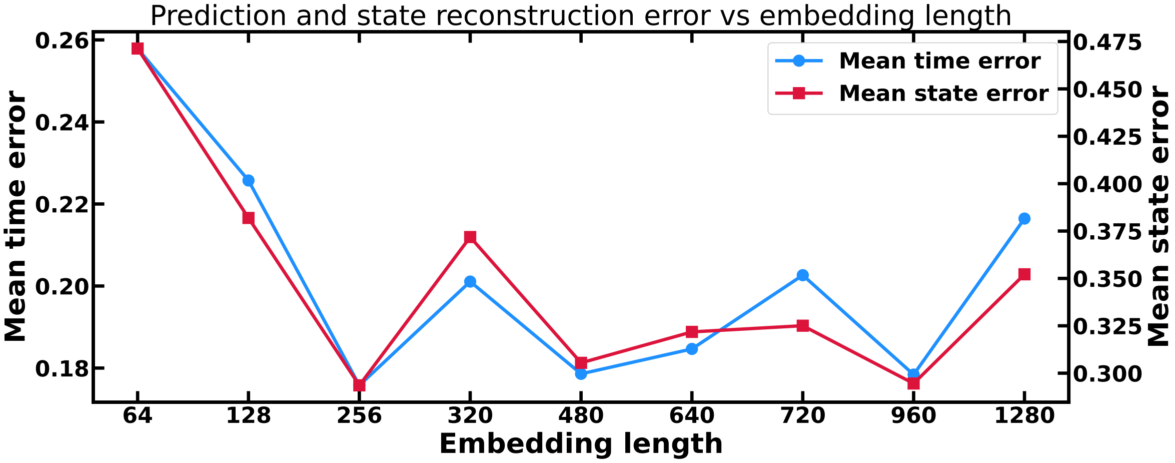


**Figure S3:** Mean temporal prediction error and mean state reconstruction error of the generated trajectories as a function of the embedding dimension, with the context length fixed at 256 states, 8 attention heads and 8 transformer layers.

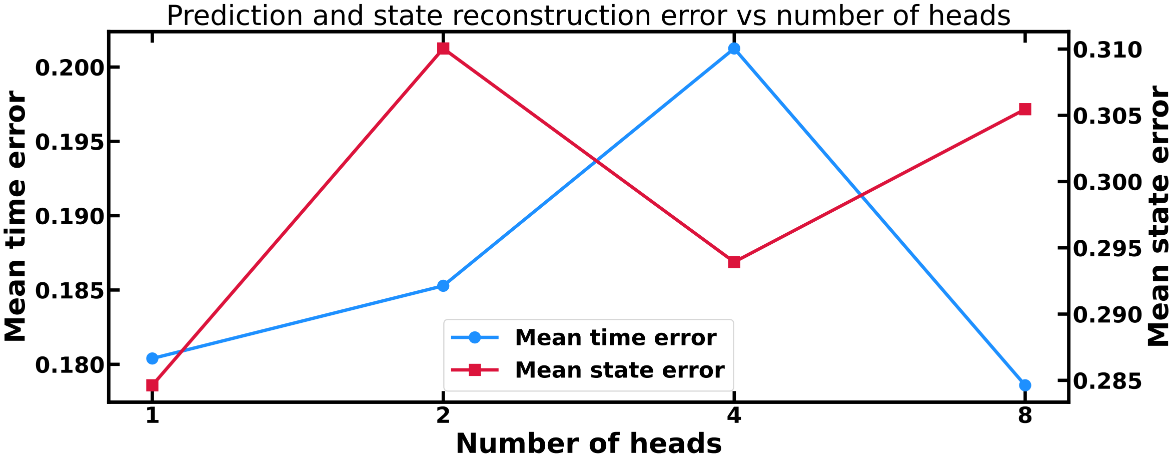


**Figure S4:** Mean temporal prediction error and mean state reconstruction error of the generated trajectories as a function of the number of self-attention heads, with the context length fixed at 256 states, an embedding dimension of 480 and 8 transformer layers.

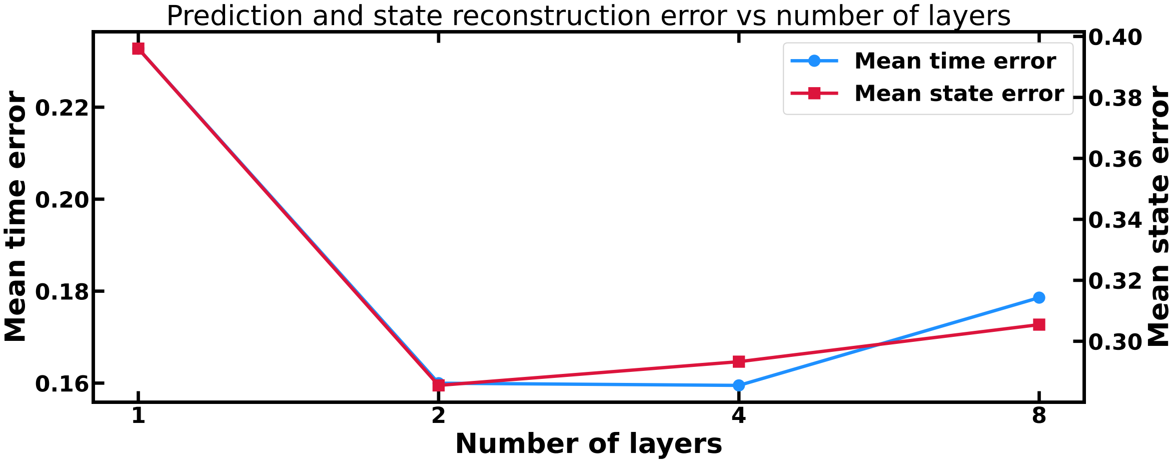


**Figure S5:** Mean temporal prediction error and mean state reconstruction error of the generated trajectories as a function of transformer depth, with the context length fixed at 256 states, an embedding dimension of 480 and 8 attention heads.

### Structural characterisation of the macrostates

The following figures report, for each macrostate, the proximity of the peptide to every PCSK9 residue and the per-residue conformational flexibility of the protein. Together they establish which surface each macrostate engages, how persistent that engagement is, and that the flexibility profile of PCSK9 is essentially invariant across the six states.

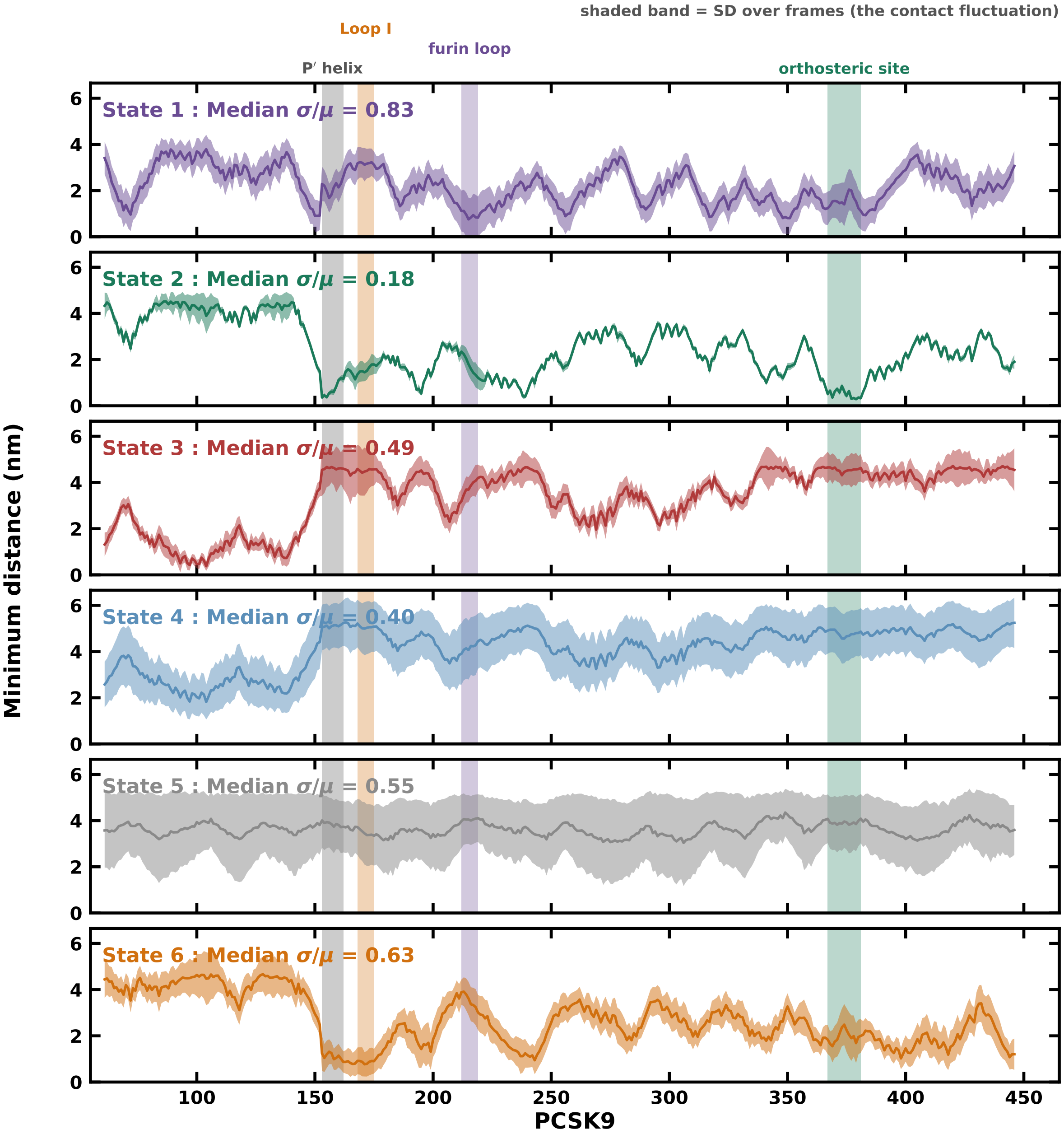


**Figure S6:** Proximity of PCSK9 to Pep2-8 in each macrostate. For each PCSK9 residue, the minimum heavy-atom distance to any peptide atom was computed for each frame. The line represents the mean over the frames assigned to the corresponding macrostate, and the shaded band indicates the standard deviation across frames, quantifying the extent of contact fluctuations. States are stacked from State 1 (top) to State 6 (bottom), and all panels share a common $y$-scale. The annotation in each panel gives the median coefficient of variation ($\sigma/\mu$) across the twenty residues closest to the peptide in that state, providing a dimensionless measure of contact stability: low values indicate a persistent interface, whereas values approaching unity indicate contacts that repeatedly break and re-form. Shaded vertical bands mark the P$'$ helix, Loop I, the furin-cleavage loop, and the orthosteric site, coloured as in Figure S7. State 2 exhibits close and minimally fluctuating contacts at the orthosteric site, whereas State 6 contacts Loop I and State 1 contacts the furin-cleavage loop, both with fluctuations comparable in magnitude to the mean distances. States 4 and 5 remain separated from the peptide across the entire sequence.

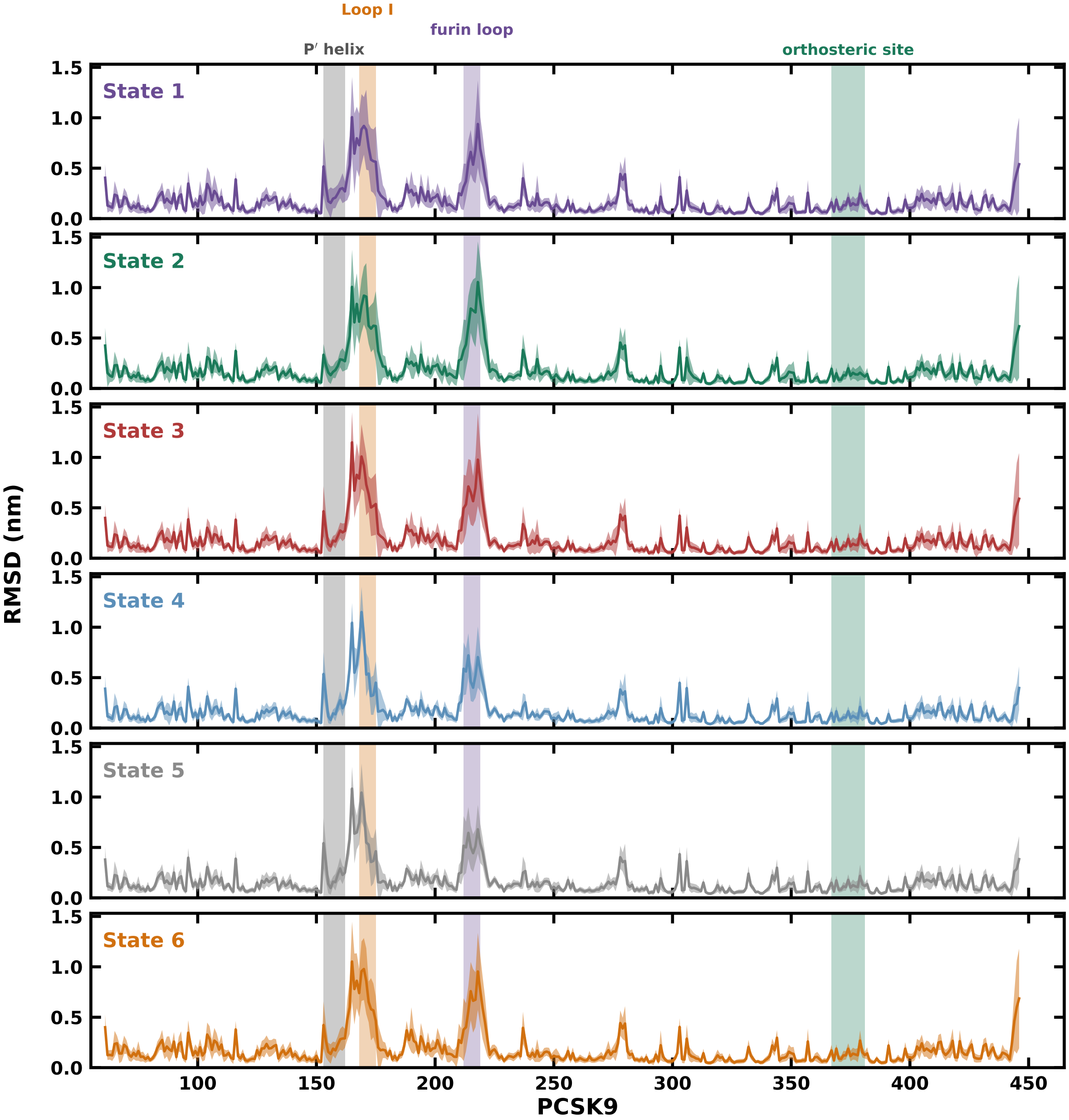


**Figure S7:** Per-residue conformational flexibility of PCSK9 in each macrostate. The mean RMSD of each PCSK9 residue was computed over the frames assigned to the corresponding macrostate, with the shaded band indicating the standard deviation across frames. States are stacked from State 1 (top) to State 6 (bottom), each in its assigned colour, and all panels share a common $y$-scale to enable direct comparison between rows. Shaded vertical bands mark the $P'$ helix (153-162, grey), Loop I (168-175, orange), the furin-cleavage loop (212-219, purple), and the orthosteric site (367-381, green). The flexibility profile is essentially invariant across the six states: Loop I and the furin-cleavage loop are the two most mobile regions of the protein in every state, including the unbound state and the bound complex, whereas the $P'$ helix remains rigid throughout. The absence of state-dependent changes in these profiles supports the conclusion that neither loop undergoes substantial ordering upon peptide binding and that the $P'$ helix does not vacate its groove in any macrostate.
